# Differential consequences of ageing in the enteric and central nervous system

**DOI:** 10.64898/2026.12.08.772365

**Authors:** Sofia Archontidi, Cajsa Helena Classon, Sofia Pavlou, Ana Carina Bon-Frauches, Lena Bourhy, Zehua Dong, Bethania Garcia Cassani, Alejandro Suárez-Bonnet, Vassilis Pachnis, Anna Laddach

**Affiliations:** Development and Homeostasis of the Nervous System Laboratory, The Francis Crick Institute, London, UK; Department of Physiology and Pharmacology, Center for Molecular Medicine, Karolinska Institutet, Stockholm, Sweden; Department of Immunology, Ophthalmology and Ear, Nose and Throat, Complutense University School Medicine and 12 de Octubre Health Research Institute (imas12), Madrid, Spain; Experimental Histopathology, The Francis Crick Institute, London, UK; Department of Pathobiology and Population Sciences, Royal Veterinary College, Hatfield, UK

## Abstract

Age-related molecular and cellular changes in the brain are increasingly recognised as risk factors for functional and cognitive decline. However, it remains unclear whether gastrointestinal dysfunction during ageing is associated with changes in the cellular and molecular architecture of the enteric nervous system (ENS), the neuroglial network that regulates intestinal physiology. To fill this knowledge gap, we have performed a multiscale characterisation of the ENS in aged and young mice. Despite marked changes in motility, no neuroglial loss or glia reactivity was detected in aged mice, while single-nucleus RNA-seq demonstrated remarkable preservation of the transcriptional profiles of enteric neurons. In contrast, we uncovered evidence that in aged animals, the transcriptional identities of spatially segregated enteric glia subtypes are eroded. Towards a systematic molecular characterisation of the entire ENS cell complement of the ageing mammalian intestine in the context of undisturbed tissue landscape, we also performed high resolution spatial transcriptomics on multi-segment gut rolls from young and aged mice. These datasets allowed us to derive a simplified and transferable classification of mouse enteric neuron subtypes across the intestine and confirm their remarkable resilience in ageing. Finally, comparison to spatial transcriptomics datasets from brain sections generated in parallel, demonstrated that, unlike central nervous system glia, ageing is not sufficient to induce a pro-inflammatory gene signature in enteric glial cells, which is known to be activated in this lineage in response to infectious challenges. Our studies suggest that cell state transitions of enteric glia may contribute to intestinal dysmotility in aged animals and highlight the remarkable resilience of ENS lineages to inflammageing.

## Introduction

Ageing is associated with impaired sensorimotor function and cognitive decline and constitutes a risk factor for the development of neurodegenerative diseases [1]. In the past, ageing research focused primarily on brain neurons but more recent studies have provided evidence for glial cell deficits as drivers for ageing-associated brain function decline [2]. This is highlighted by the enhanced vulnerability of white matter tracts of the central nervous system (CNS) to the effects of ageing [3–5]. A recurrent theme in ageing is the activation of inflammatory profiles in multiple glial cell populations in response to “inflammageing”, a chronic dysregulated state of the immune system featuring increased levels of circulating pro-inflammatory cytokines [4,6–9]. Beyond the brain, ageing is associated with functional decline in a host of peripheral organs. Among them, the gastrointestinal tract exhibits ageing-associated changes in epithelial barrier, motility (with constipation a common condition/symptom in aged individuals) and immunity [10]. Despite such changes and the central roles of the gut and the gut-brain communication axis in organismal homeostasis [11–12], our understanding of ageing-associated changes in the enteric nervous system (ENS), the central regulator of gastrointestinal physiology, is limited [13].

The ENS in vertebrates encompasses the intricate neuroglial networks that are intrinsic to the gastrointestinal wall and regulate peristalsis, epithelial secretions, blood flow and immunity [14–15]. While enteric neurons are organized into two layers of ganglionated plexuses, the outer myenteric (embedded within the muscularis externa) and the inner submucosal, enteric glial cells (EGCs) are found throughout the gut wall [16]. Enteric neurons are characterised by remarkable diversity, but can be broadly classified as motor neurons (excitatory and inhibitory), interneurons, and intrinsic primary afferent neurons (IPANs), which serve as the intrinsic sensory neurons [17]. EGCs, which have been classified based on location and morphological features [18–19] are also functionally heterogeneous with roles going beyond neuronal support to include the maintenance of tissue homeostasis and the modulation of gut immunity [20]. The expansion of high-throughput sequencing technologies has advanced the molecular characterisation of the ENS during development, homeostasis and disease and identified distinct neuronal and glial molecular subtypes, facilitating functional and mechanistic insights [21–28]. However, relatively few studies have focused on ENS ageing during the past decade and the available literature, which consists primarily of morphological and cellular studies of enteric neurons in a variety of species, often reports diverse and even conflicting observations [13,29–31]. Age-related changes in EGCs remain largely uncharacterised, however EGC Ca2+ responses were reported to be attenuated with age in mice [32], alongside with reduced expression of specific markers in rats and humans [33–34]. Notably, during immune challenge, EGCs upregulate chemokines, cytokines and interferon response genes [24,35], raising interesting questions regarding their potential roles in ageing-associated inflammation.

Here, to study the effects of healthy ageing on the neurogenic control of gastrointestinal function across biological scales, we assayed intestinal motility vis-á-vis the organisation of enteric neuroglial networks, and performed single nucleus transcriptomic profiling of enteric neurons and glial cells from the muscularis externa of young and aged mice. In addition, we performed comparative high resolution spatial transcriptomics on brain and multi-segment gut rolls from animal cohorts of similar ages. Collectively, our work provides novel insights into the cellular and molecular architecture of the mammalian ENS and demonstrates that CNS glia and enteric glia subtypes adopt distinct cell states during healthy ageing.

## Results

### Intestinal dysfunction in aged mice is not accompanied by neuroglial loss or signs of inflammation

To establish a baseline of ageing-related changes in gastrointestinal physiology, we first quantified total intestinal transit time and faecal water content in young and aged mice. Aged mice showed a significant increase in intestinal transit time and a decrease in the faecal water content (Fig. 1a, b); suggesting that our aged cohort showed signs of constipation, a common feature of ageing [30,32,36]. Our aged animals also had increased levels of faecal LCN2 (Fig. 1c), a non-specific biomarker of intestinal inflammation which increases with ageing [37–38]. Nonetheless, signs of inflammation were not present in the histopathology assessment of multi-region gut rolls of young and aged animals (Fig. 1d, e). Taken together, our analysis indicates that healthy ageing in mice is associated with reduced gastrointestinal motility and signs of inflammation in the absence of histological changes.

**Figure 1:**
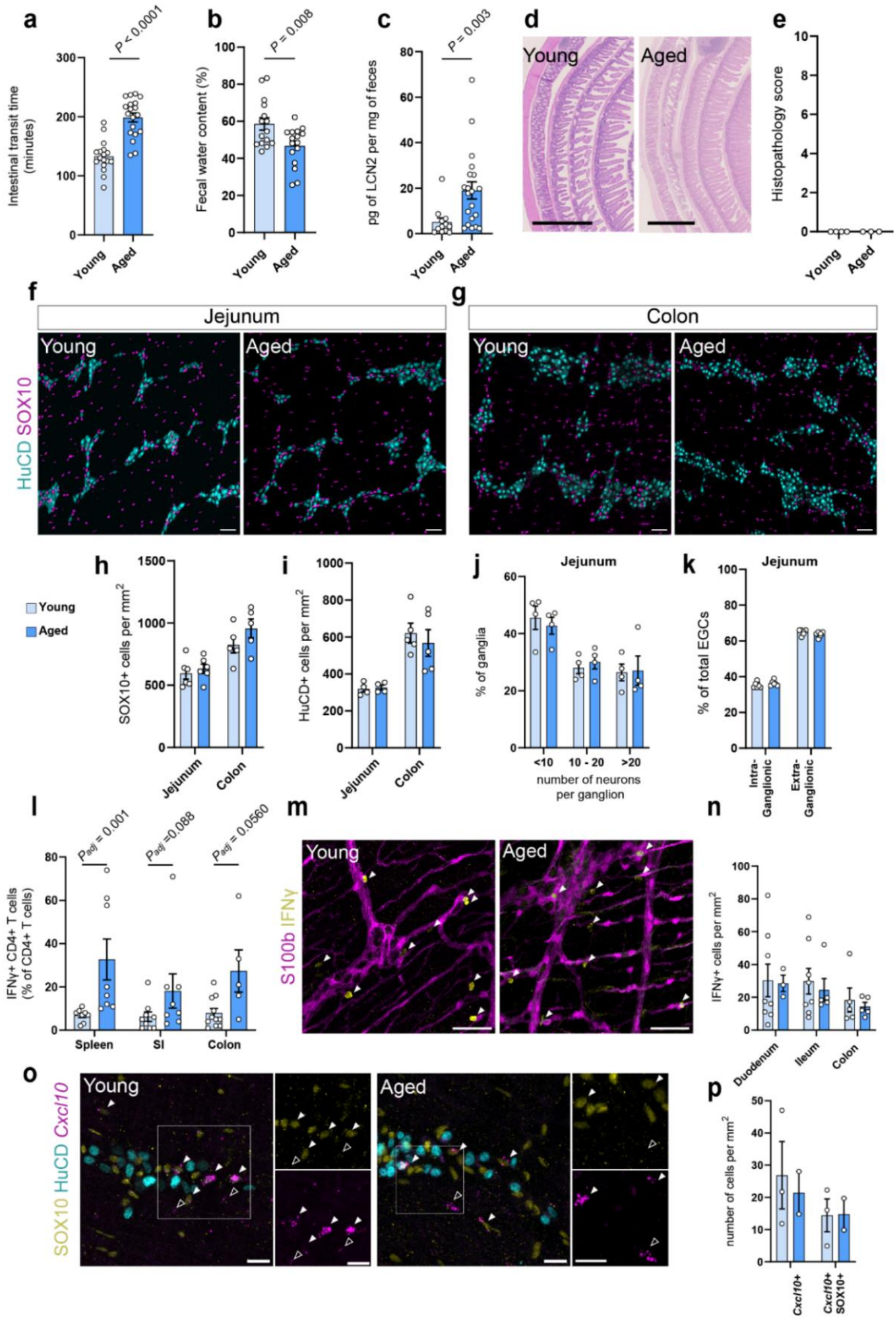
Physiological, histological and cellular characterisation of the intestine in young and aged animals. a-c) Intestinal transit time (a), faecal water content (b), and faecal lipocalin-2 levels (c) in young (2-3 months, n=12-17) and aged (16-24 months, n=16-20) *Sox10-Cre; Rosa26-Sun1/sfGFP* mice. Data are pooled from two independent experiments. d, e) Representative H&E-stained multi-region gut rolls (d) and histopathology scores (e) in young (3 months, n=4) and aged (24 months, n=3) *C57BL/6J* mice. Scale bar, 1000 μm (d). f-k) Representative confocal images of myenteric plexuses from the jejunum (f) and colon (g), immunostained for HuC/D and SOX10, with quantifications (h-k). Density of enteric glial cells (EGCs, SOX10+) (h) and neurons (HuC/D+) (i) in the myenteric plexus of jejunum and colon. Percentages of ganglia grouped by number of neurons per ganglion (j) and percentages of intra- and extra-ganglionic EGCs relative to total EGCs in the jejunum myenteric plexus. Jejunum: *Sox10-Cre; Rosa26-Sun1/sfGFP* mice (young, 2-3 months; aged, 23-24 months; n=6 per group). Colon: *Yeti* mice (young, 2-3 months; aged, 18-21 months; n=5 per group). Scale bars, 50 μm (f, g). l) Flow cytometry quantification of IFNγ-expressing CD4+ T cells from spleen, small intestine (all segments) and colon lamina propria of young (2-4 months, n=3-11) and aged (23-24 months, n=3-8) *Sox10-CreERT2(Ser26); Rosa26-tdTomato* mice. Data are pooled from two independent experiments. m-n) Representative confocal microscopy images of ileum myenteric plexuses from young (2-3 months, n=8-11) and aged (18-23 months, n=5-8) *Yeti* mice, immunostained for GFP (IFNγ) and S100b (m), with quantification of the density IFNγ-expressing cells (GFP+) in the duodenum, ileum and colon myenteric plexus (n). Scale bars, 50 μm (m). o, p) Representative confocal microscopy images of jejunum myenteric plexuses from young (3 months, n=3) and aged (18-20 months, n=2) *Yeti* mice, immunostained for HuC/D and SOX10 and combined with RNAscope for *Cxcl10* (o), with quantifications of the densities of *Cxcl10*+ and *Cxcl10*+SOX10+ cells (p). Single-color images of the boxed regions are shown on the right. Filled and open arrowheads indicate SOX10+ *Cxcl10*+ and SOX10- *Cxcl10*+ respectively. Scale bars, 20 μm (o). Data are mean ± s.e.m; each datapoint represents data from one animal. Statistical analysis: two-tailed unpaired t-test (a, b); two-tailed unpaired Mann-Whitney U-test (c); multiple two-tailed unpaired t-tests with Holm-Šídák correction (h-k), multiple two-tailed unpaired Mann-Whitney U-tests with Holm-Šídák correction (l, n).

To investigate whether reduced gut motility is due to changes in the cellular composition and organisation of intrinsic neuroglial networks, we used lineage-specific molecular markers to quantify enteric neurons (HuC/D+) and glial cells (SOX10+) in tunica muscularis (containing the myenteric plexus) of the small intestine and the colon, which is primarily responsible for intestinal motility [15]. We found no difference between young and aged mice in the density of enteric neurons and enteric glial cells in myenteric preparations from the small intestine and the colon (Fig. 1f-i). In addition, the size distribution of enteric ganglia and the relative abundance of intra-ganglionic and extra-ganglionic glial cells were similar between young and aged mice (Fig. 1j, k and Suppl. Fig. 1a, b). Therefore, we suggest that ageing is not associated with changes in the number of enteric neurons and glial cells or the architecture of enteric ganglia.

Ageing is associated with brain-wide of a transcriptional signature enriched for interferon response genes in the mouse [4]. Furthermore, previous reports have demonstrated the presence of ageing-associated inflammation in the lamina propria of the intestine and implicated IFNγ signalling as the key driver [39]. These reports prompted us to investigate the extent of an IFNγ inflammatory response in the ageing intestine. Congruent with these findings, immunoprofiling of lamina propria from small intestine and colon (and spleen as a control [40]), revealed a higher fraction of IFNγ-expressing CD4 T cells in our aged animals relative to young controls, without any change in the overall proportions (Fig. 1l and Suppl. Fig. 1g), while the other immune cell populations remained unchanged (Suppl. Fig. 1h-j).

To expand these findings, we set out to determine whether ageing is associated with changes in the IFNγ-EGC signalling axis. IFNγ activated astrocytes, oligodendrocytes and microglia are thought to represent important drivers of white matter ageing [41–42]. Interestingly, our own studies have previously demonstrated that IFNγ-expressing immune cells are located in close proximity to the myenteric plexus in adult steady state mice, while IFNγ signalling in enteric glial cells and upregulation of its target *Cxcl10* promote tissue repair following helminth infection of the small intestine [24]. Using YFP-enhanced transcript for IFNγ (*Yeti*) reporter mice [43] we confirmed that INFγ-expressing cells (GFP+) were exclusively immune cells (CD45+) and were closely associated with the EGC network (Suppl. Fig. 1c). Consistent with this, *in situ* hybridisation (RNAscope) on myenteric preparations from young animals identified a sparse population of *Cxcl10*+ cells (Suppl. Fig. 1d, e). Notably, ∼40% of the *Cxcl10*+ cells were EGCs, but *Cxcl10*+ EGCs represented fewer than 1% of total EGCs (Suppl. Fig. 1f). Importantly, upon quantification across different gut regions, we did not observe any changes in the density IFNγ+ or *Cxcl10*+ cells in the myenteric plexus upon ageing (Fig. 1m-o). Taken together, our findings indicate that, unlike the brain tissue environment or the lamina propria of the intestine, healthy ageing is not associated with activation of IFNγ signalling in the myenteric plexus.

### snRNA-seq data suggests an erosion of EGC subtype identity in ageing

To perform an unbiased characterisation of ageing-driven cell state transitions of ENS lineages, we sort-purified nuclei of enteric neurons and glial cells from the tunica muscularis of the small intestine and colon of young and aged *Sox10-Cre; Rosa26-Sun1/sfGFP* reporter mice (Fig. 2a, Suppl. Fig. 2a). After quality control and removal of contaminating non-ENS populations, our resulting datasets consisted of 10125 small intestine and 5930 colon ENS nuclei.

**Figure 2:**
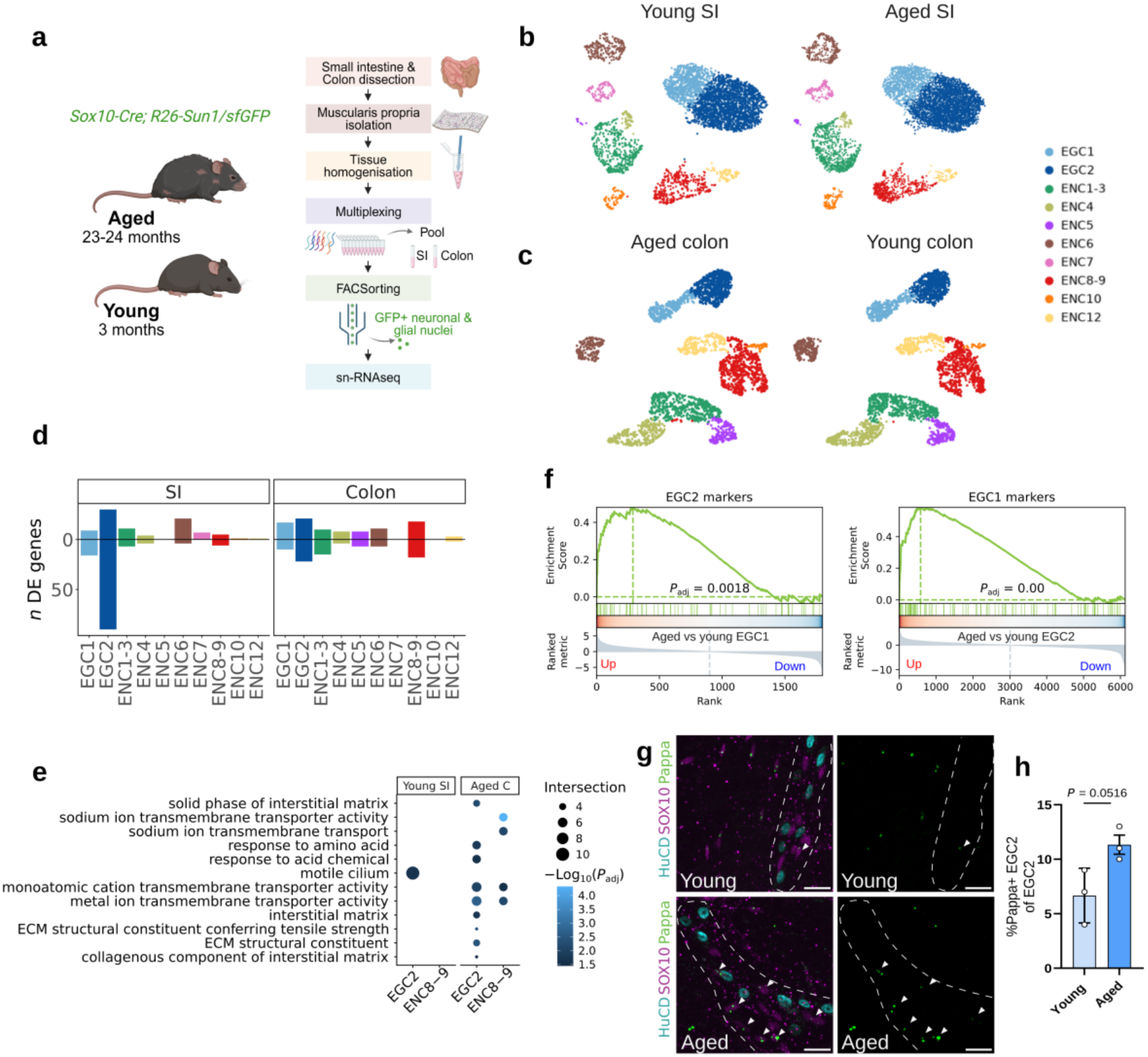
Single nucleus transcriptomics of the myenteric plexus ENS indicates transcriptional changes concomitant with decline in homeostatic function. a) Schematic showing experimental strategy for the single nucleus RNA sequencing (snRNA-seq) experiments. b, c) UMAP representations showing snRNA-seq data for ENS cells of the small intestine (b) and colon (c) for young (2-3 months, n = 8) and aged (23-24 months, n = 8) *Sox10-Cre; Rosa26-Sun1/sfGFP* mice coloured by ENS subtype. d) Bar plot showing the number of differentially expressed genes (log_2_ FC > 1, *P*_adj_ < 0.05) per ENS subtype when comparing data for aged and young mice. e) Dotplot showing GO terms overrepresented amongst genes upregulated (log_2_ FC > 0.5, padj < 0.05) in young or aged mice. The dot size represents the number of upregulated genes that overlap with a given term and the colour represents the –log_10_(*P*_adj_). f) GSEA enrichment plot showing the distribution of EGC2 (left) or EGC1 (right) SI marker genes across genes ranked by their differential expression (t-values) between young and aged SI EGC1s (left) or SI EGC2s (right). Top: Running enrichment score (ES) along the ranked list; the peak indicates the maximum deviation from zero. Middle: Vertical lines marks indicate the positions of individual genes within the ranked list. Bottom: Distribution of the ranking metric (t-value) across profiled genes. g, h) Representative confocal microscopy images of jejunum myenteric plexuses from young (2-3 months, n=3) and aged (24 months, n=3) *C57BL/6J* mice, immunostained for HuC/D and SOX10 and combined with RNAscope for *Pappa* (g), with quantification of the percentage of intra-ganglionic (EGC2) SOX10+ *Pappa*+ EGCs relative to the total EGCs (h). Single-color images of *Pappa* are shown on the right. Ganglia are outlined with dashed line. Filled arrowheads indicate SOX10+ *Pappa*+ cells within the ganglia. Scale bars, 20 μm (g). Data are mean ± s.e.m; each datapoint represents data from one animal. Statistical analysis: two-tailed unpaired t-test (h). The schematic was created on BioRender.com (a).

Dimensionality reduction and clustering of the generated datasets (Fig. 2b, c, Suppl. Fig. 2b-e) enabled the identification of two major enteric glial cell clusters (EGC1 and EGC2), which correspond to the extra-ganglionic (non-myelinating Schwann cell-like) and intra-ganglionic glial cell populations of the ENS [44–45]. In addition, we identified neuronal clusters in both datasets, which generally corresponded to those previously reported by Morarach et al., [23] for the small intestine. However, we were unable to detect the ENC11 neuronal cluster in either of our myenteric plexus datasets, while the ENC7 cluster was absent from our colonic dataset. Notably, all ENS subtypes identified were present in both young and aged animals (Fig. 2b, c). Furthermore, Scanpro analysis [46] revealed no significant differences in relative subtype proportions between young and aged animals. This suggests that ENS subtypes and their relative representation are preserved upon ageing.

Pseudobulk differential gene expression with PyDESeq2 [47–48] identified a relatively small number of up- and down regulated genes (abs(log2FC) > 1 and padj cutoff of < 0.05), in most populations of neurons and glial cells (Fig. 2d, Suppl. Figs 3, 4). Interestingly, the cell population with the largest number of downregulated genes was the intra-ganglionic EGC2 population of the small intestine (Fig. 2d, Suppl. Fig. 3). Gene set overrepresentation analysis using GProfiler [49] for differentially up- and down-regulated genes (abs(log2FC) > 0.5 and padj cutoff of < 0.05) revealed that the GO term “motile cilia” was overrepresented in this subset of glial cells from young animals (Fig. 2e). Previous studies have demonstrated that primary cilia are a signalling centre critical for astrocyte function [50], and deficits in ciliary genes can lead to structural and functional brain deficits. Therefore, our analysis suggests that primary cilia represent a signalling hub which performs neuroregulatory roles in enteric glia in at steady state but is dysregulated in ageing. Our analysis also showed that several terms associated with extracellular matrix (ECM) were overrepresented amongst genes upregulated in the EGC2 population from the colon of aged mice (Fig. 2e). This suggests that EGCs contribute to ageing-related remodelling of ECM in the intestine and may play a role in the ECM-mediated accumulation of senescent cells observed in tissues of old animals [51]. Finally, several terms associated with ion transmembrane transport were also upregulated in colonic EGC2s and ENC8-9 (Fig. 2e), suggesting neuronal excitability might be modulated upon ageing. Interestingly, our analysis failed to identify overrepresented terms associated with immune function and inflammation in enteric neurons and glial cells of aged animals.

Manual inspection of genes upregulated in EGC1 and EGC2 upon ageing indicated that several members of these lists represented specific homeostatic markers of the opposite glial cell population. GSEA analysis using EGC1 and EGC2 markers as gene sets confirmed the upregulation of EGC2 markers in aged EGC1s and the upregulation of EGC1 markers in aged EGC2s, in both the SI and colonic datasets (Fig. 2f, Suppl. Fig. 2f). We further validated this observation by quantifying the percentage of EGC2s (intraganglionic glia) that express the EGC1 marker *Pappa* in aged and young animals, using RNAscope. In agreement with our snRNA-seq results we found that a higher percentage of aged EGC2s express *Pappa* (Fig. 2g, h).

Together, our analysis suggests that ageing leads to erosion of EGC subtype identity, in line with the theoretical framework proposed by Yücel et al. [52] in which a progressive decanalization of mammalian cell identity occurs upon ageing. Furthermore, ENS cells do not appear to adopt inflammatory profiles in aged animals; rather differentially expressed genes suggest subtle functional deficits.

### Xenium spatial transcriptomics data reveals subtle remodelling of the gut and the brain upon ageing

To investigate the concerted effects of ageing on enteric neurons and glial cells across all ENS niches of the intestine, we used the high-resolution Xenium spatial transcriptomics platform to profile sections of multi-segment gut Swiss rolls (duodenum, jejunum, ileum, colon) from young (n = 3) and aged (n = 4) mice. We also compared ageing-associated changes in ENS cells and their niches to their counterparts in the CNS, by processing in parallel coronal brain sections from the same animals. In these experiments we used the Xenium Prime 5K Mouse Pan Tissue & Pathways Panel along with a 100 gene custom add-on, which included ENS subtype-specific genes and genes associated with ageing in the literature [4]. After quality control our resulting dataset consisted of 2366630 aged (323083 brain, 2043547 gut) and 1594244 young (342235 brain, 1252009 gut) cells.

Coarse grained clustering of the Xenium data identified all major populations of the mouse gut and brain (Fig. 3a, b, Suppl. Figs 5, 6a). Notably, all identified clusters contained cells from both old and young mice. Moreover, although the majority of clusters were unique to the gut or the brain, a small number of non-neuroectodermal cell types were shared, including endothelial cells, macrophages and T cells. As expected, the brain contained lower proportions of these populations. Importantly, and despite representing only a very small fraction of the intestinal cell population, our experimental strategy also identified cells of the ENS, which we subclustered to identify enteric neuronal cells (ENCs) and EGCs. We also identified multiple neuronal (BNC) and glial populations of the brain.

**Figure 3:**
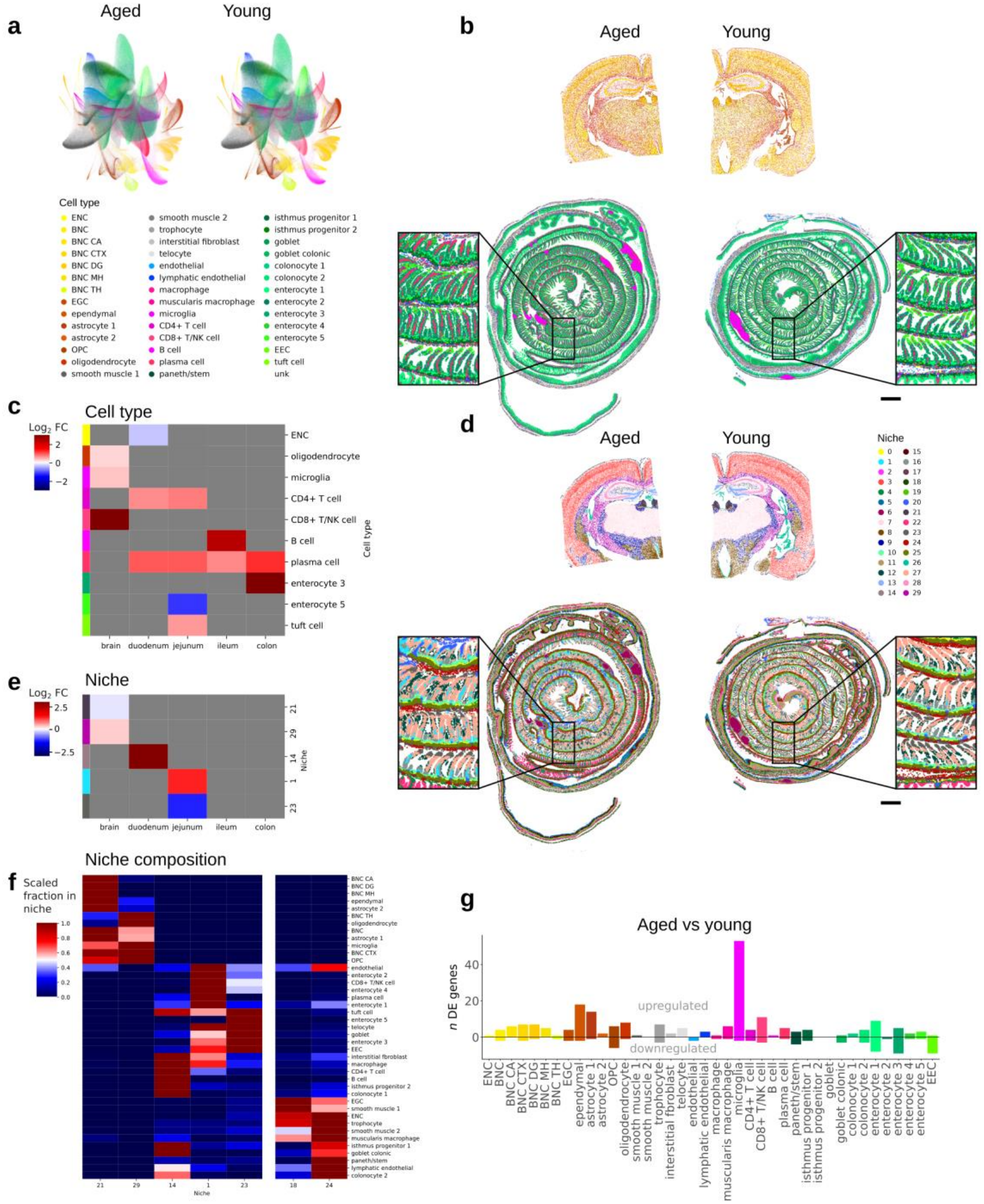
Xenium spatial transcriptomics data shows differences in cell population and niche proportions, and gene expression profiles between aged and young mice. a, b) UMAP showing Xenium data for coronal brain sections and multi-segment gut rolls from young (3 months, n = 3) and aged (24 months, n = 4) *C57BL/6J* mice coloured by cell population (a) and representative tissue sections coloured by cell population (b). Left, aged samples (top, brain; bottom, gut roll); right, young samples. Scale bar, 1000 μm (b). c) Heatmap showing the log_2_ FC in proportions of cell populations per region in aged (n = 3) vs young (n = 3) mice. Results only shown for populations comprising of > 20 cells and *P* < 0.05 (calculated in Scanpro; *P*_adj_ 0.23 -0.60). d) Representative tissue sections coloured by niche. Left, aged samples (top, brain; bottom, gut roll); right, young samples. Scale bar, 1000 μm. e) Heatmap showing the log_2_ FC in proportions of niches per region in aged (n = 3) vs young (n = 3) mice. Results only shown for niches comprising of > 1000 cells and *P* < 0.05 (calculated in Scanpro; *P*_adj_ 0.12 -0.67). f) Heatmap showing the scaled fraction of populations per niche. g) Bar plot showing the number of differentially expressed genes (log_2_ FC > 1, *P*_adj_ < 0.05) per cell population when comparing data for aged (n = 3) and young (n = 3) mice (data first subsampled to 1000 cells per cluster per biological replicate).

Next, we used Scanpro [46] to analyse differences in cell type proportions between young and old mice. We observed increased populations of CD4+ T cells, B cells and plasma cells in various gut regions of aged animals (Fig 3c). We also detected increased populations of CD8+ T cells, microglia and oligodendrocytes in the brain (Fig. 3c). Conversely, the enterocyte 5 population, located at the tip of the villus in the jejunum decreased upon ageing, whereas tuft cells were increased, suggesting a bias towards the secretory lineage (Fig. 3c). In the duodenum, a slight decrease in the proportion of ENCs was observed upon ageing, however, there was no decrease in ENC number normalised by the length of the duodenum (Suppl. Fig. 6b), suggesting that the apparent decrease was due to the enrichment of immune populations. Notably, the increase of immune cell populations in the brain and the gut, and the enhanced representation of oligodendrocytes in the brain and tuft cells in the gut, confirm earlier reports [39,53–54].

Using the CatsCradle package we reported recently [55] and k-means clustering, we identified 30 niches across the entire dataset (Fig. 3d). Most niches were unique to the gut or the brain and aligned with histological features. All niches were present in both aged and young samples, and across most samples of the same tissue. However, we observed that immune-rich niches 14 and 1 of the gut, which were located at the base of the villi in the duodenum and jejunum respectively, were increased in aged animals. In contrast, niche 23 located at the tip of the villus (jejunum) was reduced in aged animals (Fig. 3e, f). Notably, the proportions of the gut niches containing ENS cells (niches 18 and 24), did not change upon ageing (Fig. 3e, f). We also observed an increase in brain niche 29, which localises to the white matter tracts and contains microglia and oligodendrocytes, while niche 21, which is relatively devoid of oligodendrocytes but contains astrocytes and several neuronal populations including those of the medial habenula, was decreased (Fig. 3e, f).

To conclude, our dataset reveals subtle immune-centric remodelling of the gut and the brain upon ageing, in line with previous reports, with specific tissue niches constituting hotspots for age-related changes.

### Gene expression analysis highlights differential susceptibility of cell populations across the brain and gut to age-related perturbation

Next, we performed a pseudobulk differential expression analysis between young and aged animals with PyDESeq2 [47–48] using the full dataset (analysis performed per tissue) or subsampling to 1000 cells per cluster per biological replicate (analysis performed over the entire dataset). The analysis with subsampling revealed differential susceptibility of brain and gut to age-related gene expression changes. In addition to their increased number and neighbourhood representation, microglial cells showed the highest number of upregulated genes in the aged brain (Fig. 3g). Relatively high numbers of upregulated genes were also observed in ependymal cells, astrocyte 1, oligodendrocytes and oligodendrocyte progenitors (Fig. 3g). Interestingly, the gene *Foxp3* was upregulated in CD4+ T cells in the colon, suggesting an accumulation of regulatory T cells.

In line with previous reports, gene expression changes in diverse neuronal populations of the brain were more subtle than those observed in glial populations, and were dominated by the upregulation of the *Pcdhb* (protocadherin beta) gene cluster (Suppl. Fig. 7), which has been associated with decline of brain function and cognitive ability in humans [56]. Additional genes upregulated in brain neurons included ferroptosis-associated genes (Fermt1, cortex (CTX)), inflammatory mediators (*Casp1*, CTX), and the heterochronic gene *Lin28b* (dentate gyrus (DG) and CA) [57–59] (Fig. 3g; Suppl. Fig. 7).

This analysis revealed only a handful of genes that were upregulated in enteric neurons across all gut regions (Fig. 3g; Suppl. Fig. 7) Among these were *Nmu* (ileum), a neuropeptide that regulates tissue immunity in the gut [60], as well as *Prom2* (colon), which is known to be upregulated in other tissues in response to ageing (Suppl. Fig. 7).

### Enteric neuronal subtypes are preserved in aged animals

Next, we set out to investigate the potential effects of ageing on specific subtypes of mouse enteric neurons. Extending earlier morphological, molecular and functional studies, more recent transcriptomic profiling of neurons isolated from different parts of the mammalian gut, have produced various schemes of neuronal subtype classification [22–23,27–28,61]. Nevertheless, the field is still lacking a unifying classification scheme of the core neuronal subtypes of the mammalian ENS and their variation across different segments and layers of the intestine. Here, we address this limitation by analysing the transcriptional profile of the entire complement of enteric neurons present in our multi-segment gut Xenium sections. Clustering of all neurons resulted in 10 distinct subtypes (Fig. 4a). The identified clusters are in agreement with our snRNA-seq analysis (Fig. 2) and, with the exception of cluster 13, conform to the classification originally proposed by Morarach et al. [23] for myenteric neurons from the small intestine of juvenile mice. In our scheme, clusters ENC1, 2 and 3 (excitatory cholinergic neurons) and clusters ENC 8 and 9 (inhibitory nitrergic neurons) are combined into the single continuous clusters ENC1-3 and ENC8-9, respectively, as the individual subclusters are likely to represent functionally distinct states of the same neuronal subtype. Cluster 13 (ENC13) identified uniquely in our dataset is a colon-specific Vip+/Npy- subtype of enteric neurons, which neighbours the *Vip*+/*Npy*+ ENC11 cluster in UMAP space (Fig. 4a). We suggest therefore that the classification of Morarach et al. [23], as modified by our spatial transcriptomics analysis, captures the entire complement of intrinsic intestinal neurons (myenteric and submucosal neurons of all regions of the small intestine and the colon), thus offering a transferable framework for analysing the effects of healthy ageing or other physiological or pathological conditions on potential neuronal cell state transitions.

**Figure 4:**
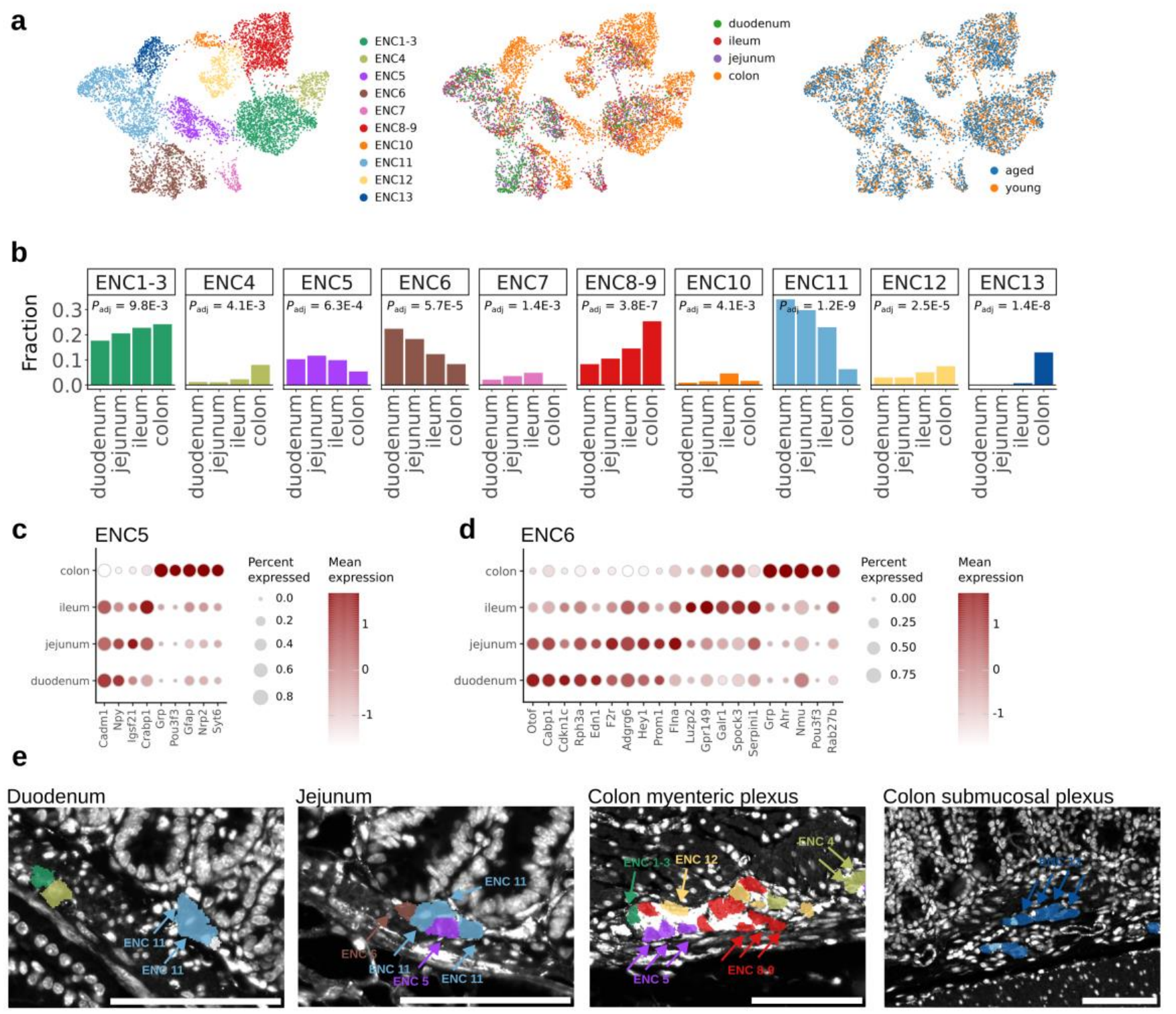
Enteric neuronal subtypes and their spatial distribution. a) UMAP showing Xenium neuronal data coloured by subcluster (left), gut region (middle) and age (right). b) Bar plots showing the fraction of each neuronal subtype per gut region. Bar plots are annotated with adjusted *P* values for the association of neuronal subtype fraction with intestinal region (calculated in Scanpro, n = 7). c) Dotplot representing the level of expression of marker genes for different gut regions within the ENC5 population. The colour scale represents the mean scaled expression level; dot size represents the percentage of cells with non-zero expression within a given population. d) Dotplot representing the level of expression of marker genes for different gut regions within the ENC6 population. The colour scale represents the mean scaled expression level; dot size represents the percentage of cells with non-zero expression within a given population. e) Close up images of representative tissue sections of the mouse gut coloured by neuronal subtype. Generated by 10x Genomics Xenium Explorer 4.11. Scale bars 100 μm.

Despite their consistent typology along the intestine, all enteric neuron subtypes showed significant regional differences in proportions (Fig. 4b). Specifically, the representation of excitatory motor neurons ENC1-3 and inhibitory motor neurons ENC8-9 was increased from the duodenum to the colon. Also, the excitatory motor neuron cluster ENC4 was enriched in the colon relative to other gut segments. The putative interneuron cluster ENC12 showed highest proportions in the colon and lowest in the jejunum and duodenum, the putative interneuron cluster ENC7 (reported to have intestinofugal projections [28]) was proportionally lowest in the colon (potentially why we could not identify this in our colonic snRNA-seq dataset), and the putative interneuron cluster ENC10 was proportionally highest in the ileum. The IPAN cluster ENC6 was proportionally decreased from the duodenum to the colon as did the submucosal putative secretomotor/vasodilator cluster ENC11 (analogous to smENC3 in Li et al., [27]). Of note, the primary location of ENC11 and ENC13 in the submucosal plexus explains why we were unable to identify these clusters in our myenteric plexus snRNA-seq datasets (Fig. 4e). Finally, the cluster ENC5 (suggested to have both IPAN and secretomotor/vasodilator functionality [27–28], was under-represented in the colon (Fig. 4b). Surprisingly, while ENC5 is a predominantly submucosal subtype in the duodenum, jejunum and ileum, visualisation of our Xenium sections showed that in the colon it localised to the myenteric plexus (Fig. 4e). Genes that marked colonic ENC5s included *Grp* and *Pou3f3*, both previously reported to be upregulated in colonic neurons [22] as well as *Nrp2* and *Syt6* (Fig. 4c). Interestingly, *Grp* and *Pou3f3* were also markers of other colonic neurons, however *Ahr*, a microbiota-induced gene which allows the ENS to respond to microbial signals from the luminal environment [62] was specifically expressed by the colonic ENC6 population (Fig. 4d).

Despite the regional specificity of subtype proportions, no significant differences were observed when comparing aged and young animals. Furthermore, very few genes were differentially expressed between young and aged animals within subclusters. These included the sensory peptide *Tac1*, with immunoregulatory [63] and *Serpini1* (encoding neuroserpin) with roles in synaptic plasticity, neuroprotection and degeneration [64], upregulated in ENC8-9 in the colon. We also found *Penk*, which encodes an opioid precursor [65], upregulated in ENC12 in the ileum and *Nell1*, encoding a secreted glycoprotein with diverse, including anti-inflammatory functions [66], upregulated in ENC13 in the colon.

Taken together our results show that enteric neuronal subtypes and their regional localisation are remarkably well preserved upon ageing. Furthermore, we have discovered previously unreported structure in the spatial distribution of enteric neurons.

### Enteric glia demonstrate resilience to inflammageing

The relatively large numbers of upregulated genes in aged brain glial populations encoded immunomodulators, such as cytokines, chemokines, complement factors (in astrocytes and oligodendrocytes), as well as genes associated with interferon signalling (particularly in ependymal cells) (Fig. 3g, Suppl. Fig. 8). Interestingly, several of these genes are part of the proinflammatory signature of astrocytes activated in response to LPS, transient ischemia or reactive microglia [67–68] (Fig. 5a). Interestingly, several immune related genes known to be upregulated in EGCs in response to helminths and in IBD [24] were also upregulated upon ageing in glial cells of the brain, particularly in ependymal cells, astrocytes and oligodendrocytes (Fig. 5b). In contrast, we found that the challenge-induced proinflammatory signatures of both astrocytes and EGCs were underrepresented amongst ageing-upregulated genes in enteric glia in all regions of the gut (Fig. 5a, b, Suppl. Fig. 9c, d). Despite their failure to be upregulated upon ageing, several genes of the glial (brain and gut) activation signatures were expressed by EGCs at higher baseline levels relative to astrocytes and oligodendrocytes (Fig. 5c, d). Ependymal cells also expressed higher levels of interferon signalling genes than astrocytes and oligodendrocytes in young animals, but, unlike enteric glial cells, further upregulated these upon ageing (Fig. 5c, d). Therefore, EGCs appear comparatively resilient to age-related inflammatory changes, although they express a base-line level of certain inflammatory mediators, suggesting that these play a role in their homeostatic function.

**Figure 5:**
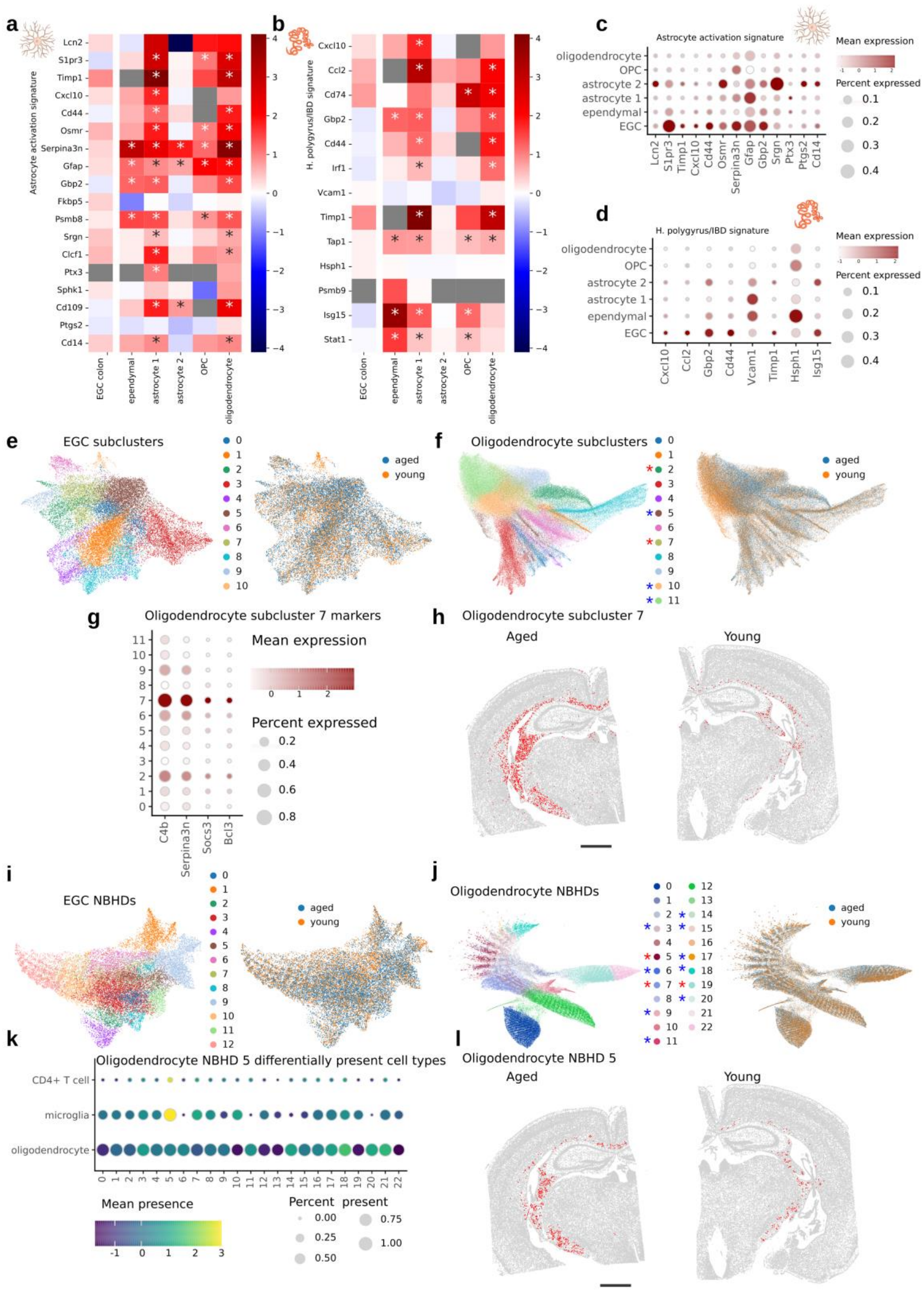
Age-associated molecular changes in glial populations of the gut and the brain. a) Heatmap showing log_2_ FC for astrocyte activation signature genes [67–68] in aged (n = 3) vs young (n = 3) mice for glial populations of the gut and the brain. Asterisks denote significant differential expression (*P*_adj_ <0.05). b) Heatmap showing log2 FC for H. polygyrus/IBD signature genes [24] in aged (n = 3) vs young (n = 3) mice for glial populations of the gut and the brain. Asterisks denote significant differential expression (*P*_adj_ <0.05). c) Dotplot representing the level of expression of astrocyte activation signature genes [67–68]) in young mice (n = 3) for glial populations of the gut and the brain. The colour scale represents the scaled mean expression level; dot size represents the percentage of cells with non-zero expression within a given population. d) Dotplot representing the level of expression of H. polygyrus/IBD activation signature genes [24] in young mice (n = 3) for glial populations of the gut and the brain. The colour scale represents the scaled mean expression level; dot size represents the percentage of cells with non-zero expression within a given population. e-f) UMAPs showing e) Xenium EGC data, f) Xenium oligodendrocyte data, coloured by subcluster (left) and age (right). Any subclusters which are significantly (*P*_adj_ < 0.05) proportionally increased or decreased in aged (n = 3) vs young (n = 3) animals are denoted with a red or blue asterisks respectively in the legend. g) Dotplot representing the level of expression of oligodendrocyte subcluster 7 markers across all oligodendrocyte subclusters. The colour scale represents the scaled mean expression level; dot size represents the percentage of cells with non-zero expression within a given population. h) Representative coronal brain sections from young and aged mice showing the location of oligodendrocyte subcluster 7 in red. Scale bar 1000 μm. i-j) UMAPs of i) EGC neighbourhoods, j) oligodendrocyte neighbourhoods identified in Xenium data, coloured by neighbourhood type. Any neighbourhood types which are significantly (*P*_adj_ < 0.05) proportionally increased or decreased in aged (n = 3) vs young (n = 3) animals are denoted with a red or blue asterisks respectively in the legend. k) Dotplot representing cell types differentially present in oligodendrocyte neighbourhood (NBHD) 5. The colour scale represents the scaled mean number of a cell type within a neighbourhood; dot size represents the percentage of neighbourhoods that contain a cell type within a given neighbourhood type. l) Representative coronal brain sections from young and aged mice showing the location of oligodendrocyte NBHD5 in red. Scale bar 1000 μm.

The discordant response to ageing of EGCs and brain glial cells raised the possibility that a small population of activated enteric glia remained undetected by our differential gene expression analysis. To explore this possibility, we performed dimensionality reduction and clustering on the enteric glial subset of the datasets and compared the resulting subcluster proportions between young and aged animals using Scanpro [46] (Fig. 5e). Despite the high-resolution sub-clustering, we were still unable to detect an activated subcluster enriched in immune gene transcripts. Indeed, we failed to detect any subclusters enriched in aged samples (both at a fine-grained resolution and coarser-grained resolution), a finding that aligns with our single snRNA-seq analysis (Suppl. Fig. 9a, b). Of note, an identified Schwann-cell like cluster dominated by a single young sample localised to the mesentery (Suppl. Fig. 9c, d). In contrast to the intestine, when we performed similar analyses on glial subsets of the brain (ependymal cells, astrocytes, OPCs and oligodendrocytes) we identified both subclusters which were significantly enriched and others depleted in aged animals (Fig. 5f, Suppl. Fig. 9e-g). Moreover, markers for subclusters enriched in aged samples included genes associated with inflammageing, such as *C4b* and *Serpina3n* [24] (Fig. 5g), and they were spatially localised to regions near ventricles and the white matter tracts (Fig. 5h). This agrees with previous reports that these regions are hotspots for inflammageing [4,54,69].

Finally, we investigated whether the local gliocentric neighbourhoods of brain and enteric glial cells changed upon ageing using our CatsCradle package. For enteric glial cells we identified diverse neighbourhood types along the crypt to villus axis, however we did not identify neighbourhood types which were enriched upon ageing (Fig. 5i). In comparison, neighbourhoods were most strikingly remodelled for oligodendrocytes (Fig. 5j), as well as OPCs (Suppl. Fig. 9h), with neighbourhood types (e.g. NBHD5) including CD4+ T cells and microglia enriched in aged animals (Fig. 5k), which localise to the white matter tracts and ventricles (Fig. 5l).

In conclusion, our Xenium data, in line with our single nuclei data suggests enteric glial cells are resilient to inflammation, and any remodelling of their environment is minimal. In contrast, brain glia are more susceptible to inflammageing and, in agreement with a body of literature [4,54,69] we identify the white matter tracts and ventricles as a hotspot for age-related transcriptomic and neighbourhood changes.

## Discussion

Our work has shown that both glia and neurons of the ENS are resilient to neurodegeneration and inflammageing. Despite changes in intestinal motility with ageing, the assays we used suggest that the ENS network is remarkably preserved, in terms of numbers of neurons (total and per ganglion), as well as neuronal subtype proportions and their regional distribution. However, the observed gene expression changes may contribute to functional deficits that manifest upon ageing. We propose that dysregulation of the ENS in the context of ageing is likely to emerge from the combined and cumulative effects of measurable but subtle changes in the activity and molecular properties of intestinal neural circuits. Such age-related changes may constitute a cellular and tissue substrate that exaggerates potentially detrimental effects of perturbations, which would otherwise be innocuous.

There are conflicting reports in the literature regarding enteric neuronal numbers in aged animals and proposed sources of this variation have been discussed in several reviews attempting to reconcile the available findings [13,31]. These include differences in species, age range, intestinal region, tissue preparation, quantification methods and marker choice, as well as well as environmental differences, such as dietary factors, and housing conditions. In our data neuronal numbers, in the myenteric plexus of the jejunum and mid-colon did not change with age. Although, neuronal numbers were not quantified in more proximal and distal segments of the intestines or in the submucosal plexus, this lack of change was supported by our two transcriptomic datasets. Our single-nucleus data from small intestine and colon myenteric plexus showed maintenance in neuronal subtype proportions between young and aged mice, and our multi-region spatial atlas demonstrated that subtypes were remarkably well preserved. The combination of these independent approaches reduces the bias introduced by tissue preparation, cell isolation and potential differences in marker detection by immunostaining. Controversial reports that suggest there are mesoderm-derived enteric neurons in aged animals [70]. However, we found that even in aged *Sox10-Cre; Rosa26-Sun1/sfGFP* animals all neurons were labelled. Furthermore, in our Xenium spatial transcriptomics data, where we capture all enteric neurons in the tissue profiled, we did not see an upregulation of Met in aged animals.

Notably, age-related molecular changes in EGCs contrast to those observed for glial populations of the brain where, in the same mice, we can clearly identify hallmarks of inflammation, in line with previous reports in the literature [4,9,24,42]. We initially found this surprising. The ENS resides in the gut, a barrier organ which must continuously respond to challenges and maintain immune homeostasis. Moreover, as we had previously seen the upregulation of immune-related genes in response to *H. polygyrus* infection and IBD [24], we had expected that the same genes might be upregulated in aged animals. However, it is possible that as the ENS is continuously in a less protected environment than the CNS, it can continuously respond to low-grade challenges without homeostasis being perturbed. Indeed, many genes associated with glial activation were expressed at higher baseline levels in enteric glia than in most brain glial populations in young animals but were not upregulated upon ageing. Brain neurons and glia are comparatively protected by the blood brain barrier in young animals. The perturbation of this barrier upon ageing is believed to be a key-driver of age-related changes in the brain. In agreement with this and previous reports in the literature, we observe a hotspot for inflammageing-related changes close to the ventricles, as well as the nearby white matter tracts, where the degradation of myelin has been reported to contribute to inflammageing. The absence of myelin in the ENS might further support its resilience.

Our study not only provides a unique comparative insight into CNS and ENS aging, but also the first high resolution spatial atlas of enteric neuronal subtype organisation, across gut segments and layers. We anticipate this will provide a foundation to further elucidate the functional roles of enteric neuronal subtypes.

## Acknowledgements

We thank the staff at the Science Technology Platforms (STPs) at The Francis Crick Institute for their expert support. We particularly acknowledge the Genomics STP for their contributions to the single-nucleus capture experiment, library construction, and sequencing (Hubert Slawinski, Robert Gunn, Sam Jones, and Marg Crawford), as well as their contributions to the Xenium spatial transcriptomics experiments (Emma Connick, Monica Streubig and Vicky Dearing). We also particularly acknowledge the Experimental Histopathology STP (Nisha Bhardwaj, Ania Mikolajczak and Mary Green) for their contributions to the Xenium spatial transcriptomics experiments. We also thank the colleagues from the Flow Cytometry STP for the help with nuclei sorting and the colleagues from the Biological Research Facility (S. Sesay, J. Moodie, A.Haxhia, A. Vanderplank, R. Subramaniam) for their support with animal husbandry and monitoring. We also thank all members of the Pachnis laboratory for useful advice and discussions, and F. Progatzky for the breeding and maintenance of some of the *Sox10-Cre; Rosa26-Sun1/sfGFP* experimental mice used.

This work was supported by the Francis Crick Institute, which receives its core funding from Cancer Research UK (FC001128, FC001159), the UK Medical Research Council (FC001128, FC001159) and the Wellcome Trust (FC001128, FC001159). A.L. was supported by an Early Career Award from the Wellcome Trust (225712/Z/22/Z). S.A. was recipient of an MSCA-PF 2022 which was funded by UK Research and Innovation (UKRI) under the UK government’s Horizon Europe funding Guarantee (EP/Y036840/1). V.P. acknowledges additional funding from the Wellcome Trust (212300/Z/18/Z).

## Author contributions

Conceptualization: S.A., A.L., and V.P.

Investigation: S.A. (most experiments with help from other authors, computational analysis for single-nucleus RNA-seq); C.H.C. and S.P. (assisted with tissue dissections for nuclei/cell isolation, nuclei and immune cell isolation and performed flow cytometry analysis); A.C.B.F. (assisted with tissue dissections for nuclei/cell isolation, nuclei and immune cell isolation); L.B., Z.D., and B.G.C. (assisted with tissue dissections for nuclei/cell isolation); A.S.B. (histopathology); A.L. (computational analysis for single-nucleus RNA-seq and for Xenium spatial transcriptomics).

Visualisation: S.A. and A.L.

Writing of the original draft: S.A., A.L., and V.P. Supervision: A.L. and V.P.

C.H.C. and S.P. contributed equally and are listed in alphabetical order.

## Methods

### Mice

All animal procedures were carried out at The Francis Crick Institute in accordance with the regulatory standards of the UK Home Office (ASPA 1986) and the ARRIVE guidelines and approved by the local Animal Welfare and Ethics Review Body (AWERB). Mice were housed and bred under specific pathogen-free conditions (SPF) in individually ventilated cages under a 12 h light–dark cycle at ambient temperature (19 °C–21 °C) and humidity (45–55%). Standard food and water were provided ad libitum.

*C57BL/6J mice were purchased from Charles River and were maintained for 4 weeks before tissue harvest. The rest of the mice were bred and maintained at The Francis Crick Institute and their generation has been previously described: Sox10-Cre (Tg(Sox10-cre)1Wdr; MGI:3586900* [71]) Rosa26-Sun1/sfGFP, (*Gt(ROSA)26Sortm5(CAG-Sun1/sfGFP)Nat* ; MGI: 5443817 [72]), *Yeti* (*B6.129P2-Ifngtm1Lky* MGI: 3665254 [43]), *Sox10-CreERT2(Ser26)* (*Tg(Sox10-icre/ERT2)26Vpa*; MGI: 5301107 [73]), *Rosa26-tdTomato* (*Gt(ROSA)26Sortm14(CAG-tdTomato)Hze*; MGI: 3809524 [74]).

Young (2-4 months) and aged (16-24 months) mice of both sexes were used throughout the study, except for *C57BL*/6J mice for which only males were used due to limited availability of animals. Details about the mice used for each experiment and exact ages are provided in the figure legends.

### Total intestinal transit time

Mice were individually placed into cages without bedding and were provided with access to food and HydroGel (Clear H_2_O). Mice were administered 5 mg of 70 kDa fluorescein isothiocyanate (FITC)-conjugated dextran (Sigma-Aldrich, 46945) diluted in sterile PBS via oral gavage (0.2 mL per mouse, of a 25 mg/mL FITC-dextran solution). The procedure was performed at the onset of the dark cycle under red light conditions. The total intestinal transit time was calculated as the time from the administration until the extrusion of the first fluorescence pellet, identified using a fluorescent torch.

### Faecal water content

Fresh faecal pellets were collected and placed directly in preweight Eppendorf tubes. Tubes were weighed once more to define the faecal weight. Pellets were frozen-dried overnight using a benchtop freeze dryer (Labconco FreeZone 4.5L, Kansas City, MO). Tubes were weighed after lyophilisation to define the dry faecal weight. Faecal water content was calculated as (faecal weight – dry faecal weight)/ faecal weight) ×100.

### LCN2 ELISA

Fresh faecal pellets were collected in preweight Eppendorf tubes, and tubes were weighed to define the faecal weight. Pellets were then manually homogenised in 0.5 mL PBS-Tween20 0.1% v/v using pellet pestles. Homogenates were centrifuged at 10000 × g for 10 minutes at 4°C and supernatants were collected and stored at -70°C until further processing. LCN2 in the extracts was measured with colorimetric solid phase sandwich ELISA using the Mouse Lipocalin-2/NGAL DuoSet ELISA (DY1857, R&D Systems) with the DuoSet ELISA Ancillary Reagent Kit 2 (DY008C, R&D Systems), according to the manufacturers’ instructions.

### Histopathology

For histopathological analysis, tissue samples were prepared as multi-region gut rolls (also known as gut Swiss rolls). Following fixation in 10% neutral buffered formalin for 24 hours at room temperature, flat-fixed segments of duodenum, jejunum, ileum and colon were combined to form a multi-region gut roll. The gut rolls were then embedded in paraffin wax.

Three µm-thick, formalin-fixed, paraffin-embedded (FFPE) sections from multi-region gut rolls were stained with haematoxylin & eosin (HE) and examined by a board-certified Veterinary Pathologist (A.S.B). Histopathological assessment was performed blind to experimental grouping using a light microscope (Olympus BX43). Parameters evaluated and scored included epithelial hyperplasia and/or goblet cell depletion, inflammation and area affected.

### Dissection of the tunica muscularis

Tunica muscularis from small intestine and colon was isolated as previously described [18,75]. Tissues were either fixed and processed for Immunofluorescence and *in situ* hybridization (RNAscope) or placed in cryovials and snap frozen in liquid nitrogen and maintained at -70°C for subsequent nuclei isolation.

### Immunofluorescence

Isolated tunica muscularis tissues were stretched and pinned onto Sylgard-coated dishes (Sylgard 184 Elastomer, Dow Corning) using insect pins (0.2 mm, Agar Scientific), and fixed overnight in 4% ice-cold paraformaldehyde at 4°C. Fixed tissue samples were washed with PBS (3 washes, 20 minutes each) and transferred to 48 well plates for permeabilisation and blocking in PBS containing 10% normal donkey serum and either 0.5 % Triton X-100 (for small intestine samples) or 1 % Triton X-100 (for colon samples) for 2 hours at room temperature. Samples were then incubated with primary antibodies overnight at 4°C. Following primary antibody incubation, samples were washed with PBS (3 washes, 20 minutes each) and subsequently incubated in secondary antibodies for 2 hours at room temperature. DAPI (2.5 μg/mL, Thermo Fisher Scientific, D1306) was added to the secondary antibody mix. After staining, samples were again washed in PBS (3 washes, 20 minutes each) and mounted onto glass slides using Fluoromount-G (15586276, Invitrogen).

Primary antibodies: goat anti SOX10 (1:500; AF2854, R&D Systems), rabbit anti HuC/D (1:500; ab184267, Abcam), chicken anti GFP (1:500; ab13970, Abcam), rabbit anti S100b (1:500; ab52642, Abcam), rat anti CD45 (1:200; 103101, BioLegend)

Secondary antibodies: Secondary antibodies were donkey hosted Alexa Fluor 488, Alexa Fluor 568 and Alexa Fluor 647 (diluted 1:500 in the corresponding blocking solution; Invitrogen).

### Fluorescence *in situ* hybridization

Washed, flat-fixed tunica muscularis samples were processed for fluorescence in situ hybridization using the Advanced Cell Diagnostics RNAscope® Multiplex Fluorescent Reagent Kit V2 (323100), according to the manufacturer’s instructions. The tissues were transferred to a flat-bottom 96-well plate and following H_2_O_2_ treatment and ethanol dehydration steps, they were treated with RNAscope Protease III for 30 minutes at room temperature. Next, the tissues were incubated overnight at 40°C in a HybEZ oven (ACD) with the following RNAscope target probes: RNAscope® Probe -Mm-Cxcl10 (408921) and RNAscope® Probe -Mm – Pappa (443921). After hybridisation, AMP steps (AMP1, AMP2, AMP3) were performed, followed by the HRP-C1 step. For the fluorophore step, tissues were incubated Opal 520 dye (Akoya Biosciences, FP1487001KT), diluted 1:1000 in RNAscope TSA Buffer, for 30 minutes at 40°C, followed by the final HRP blocker step. Immunofluorescence was carried out after RNAscope as described above.

### Microscopy and image analysis

Confocal z-stacks (2 μm step size) were acquired using an upright Olympus FV3000 confocal laser scanning microscope using the FV31S-SW software with standard excitation and emission settings, and ×10, or ×20 objectives. Four to eight images of random, non-overlapping areas were taken from each tunica muscularis sample.

The images were processed using Fiji (ImageJ, version 1.54f) and maximum intensity projections of z-stacks were generated. IFNγ+ and RNAscope positive cells were counted manually using the Cell Counter plugin in Fiji. Neurons and glial cells were quantified using the Icy software [76]. Ganglia were manually outlined as regions of interest (ROIs). SOX10+ and HuC/D+ cells within and outside the annotated ganglia were counted using the Spot detector function.

### Immune cell isolation and flow cytometry

For immune cell isolation from small intestines and colons, tissue containing the lamina propria and the epithelial layer was dissected, and Peyer’s patches were removed from the small intestines. Tissues were minced with scissors and digested in 2 mL HBSS containing 150 µg Liberase TL (0540102001; Roche) for 20 minutes at 37° C. Digested tissues were triturated through a needle 19G × 1’’ needle attached to a 1 mL syringe, filtered through a 100 μm strainer into a 50 mL tube, and washed with FACS buffer (PBS containing 2% FBS; 300 × g for 5 minutes at 4°C).

For immune cells isolation from spleens, spleens were mashed through a 100 μm strainer into a 50 mL tube using a syringe plunger and washed with FACS buffer. Pelleted cells were resuspended in 2 mL 1X RBC lysis buffer (00-4333-57; eBioscience) for 5 minutes, followed by another wash with FACS buffer.

Cells were transferred to IMDM supplied with 1% penicillin-strepomycin, 1% glutamine and 8% FBS, and stimulated with Cell Activation Cocktail with Brefeldin A (1:500; 423303, Biolegend) for 4 h in 5% CO2 at 37 °C. After washing, cells were incubated with LIVE/DEAD™ Fixable Near-IR Dead Cell Stain (1:1000 in PBS; L10119, Life Technologies) for 30 minutes at 4 °C. Cells were washed again and incubated with a surface antibody mix containing FcR block (1:100; 55314, BD Pharmingen) for 30 min at 4 °C. After washing, fixed and permeabilized using the Foxp3 staining kit (00-5523-00, eBioscience) according to the manufacturers’ instructions. Next, the cells were stained with IFNg (1:200; APC, 554413 BD Pharmingen) in 1X Permeabilization buffer for 30 min at 4 °C. Finally, cells were washed, filtered and resuspended in FACS buffer containing counting beads (CountBright Absolute Counting Beads, C36950, Invitrogen). Data were acquired on a ZE5 cell analyser (Bio-Rad) and analysed in FlowJo (version 10). Antibodies used for surface staining: CD45 (1:200; AF700, 103128, BioLegend), TCRb (1:200; PerCP-Cy55, 109228, BioLegend), CD4 (1:400; BV711, 100549, BioLegend), CD8a (1:200; BV785, 100750, BioLegend), TCR γ/δ (1:200; BV605, 118129, BioLegend), NK1.1 (1:200; APCCy7, 156509, BioLegend).

### Nuclei isolation from snap frozen tunica muscularis samples

The protocol was optimized based on demonstrated protocols from 10x Genomics (CG000124, CG000375, CG000391). Snap-frozen tunica muscularis tissue samples were transferred into 1.5 mL Eppendorf tubes and minced into small pieces (∼1-2 mm, approximately the size of a rice grain). Samples were homogenized on ice by stroking 15 times with a pellet pestle in 300 µL of nuclei isolation buffer (10 mM Tris-HCl, pH 7.4, 10 mM NaCl, 3 mM MgCl_2_, 0.1% NP-40 in nuclease-free water). An additional 1 mL of nuclei isolation buffer was added and samples were gently mixed and incubated on ice for 5 minutes. The lysate was filtered through a 40 µm strainer into a round-bottom FACS tube. After filtering, 3 mL of wash buffer (1% BSA, 0.2 U/µL RNase inhibitor (RNASIN PLUS; Promega, N2615) in PBS (without Ca^2+^and Mg^2+^) was added and samples were centrifuged at 500 × g for 10 minutes at 4°C in a swing-out rotor centrifuge. The wash step was repeated with 4.5 mL of fresh wash buffer. The resulting nuclei pellet was resuspended in 100 µL of multiplexing oligos from the Chromium 3′ CellPlex Kit (10x Genomics, PN-1000261) and incubated at room temperature for 5 minutes. Following incubation, samples were washed twice as described above. Nuclei pellets were resuspended in 200 µL of wash buffer, pooled into a single FACS tube and stained with 7-AAD to distinguish intact nuclei. Fluorescence-activated nuclei sorting was performed on FACS Aria (BD Biosciences). Sorted nuclei were collected into low-bind tubes and processed immediately for library preparation.

### Single nucleus RNA sequencing

The concentration and viability of the single-cell suspension were assessed using acridine orange (AO) and propidium iodide (PI) staining on a Luna-FX7 Automatic Cell Counter. Approximately 30,000–40,000 cells were loaded onto a Chromium chip and partitioned into nanoliter-scale Gel Beads-in-Emulsion (GEMs) using the Chromium Controller and Chromium Next GEM Single Cell 3′ Reagent Kits v3.1 (Dual Index).

Within each GEM, cells were lysed, releasing cellular mRNA and CMO feature barcode oligonucleotides, which were captured by barcoded gel beads during reverse transcription. A pool of approximately 3.5 million 10x barcodes was sampled to uniquely index the transcriptome of each individual cell, such that all cDNA and feature barcode molecules generated within a GEM shared a common cell barcode. Following reverse transcription and cDNA amplification, separate gene expression and Cell Multiplexing (feature barcode) libraries were constructed according to the manufacturer’s protocol (Chromium Next GEM Single Cell 3′ Reagent Kits v3.1 with Feature Barcode Technology for Cell Multiplexing, CG000388).

Libraries were sequenced on an Illumina NovaSeq6000 platform.

### Analysis of single nucleus RNA sequencing data

Reads were aligned to the Ensembl GRCm38 using 10x Genomics Cell Ranger 7.0.1. Ambient RNA was removed using Cellbender 2.0.0 [77]. CellPlex data were used to bioinformatically demultiplex pooled samples and identify and exclude multiplets prior to downstream analysis. Data was analysed in SCANPY (v1.9.3 and v1.12.2) [78]. Cells with >250 features were retained for downstream analysis. Predicted doublets were filtered using Scrublet [79] on a per run basis. Genes detected in fewer than 10 cells were omitted from further analysis. Counts were normalised to counts per 10,000 and log transformed (after the addition of a pseudocount of 1). The top 2000 most highly variable genes were detected in SCANPY (flavor = ‘seurat_v3’) and used as input to PCA. The first 20 PCs were selected for dimensionality reduction (UMAP) and clustering using the Leiden algorithm (resolution 0.8). ENS clusters were subset from the resulting dataset based on the expression of glial marker genes (Sox10, S100b, Scn7a) and the neuronal marker Elavl4.

The ENS subset of the data was analysed as follows. The top 1000 most highly variable genes were detected in SCANPY (flavor = ‘seurat_v3’) and used as input to PCA. Data for different samples was integrated using the harmony algorithm accessed through SCANPY. The top 15 harmony dimensions were selected for dimensionality reduction (UMAP) and clustering using the Leiden algorithm at various resolutions. A resolution of 0.5 was chosen as a starting point for manual curation (further subclustering/merging of clusters with similar gene expression profiles) for both the small intestine and the colon datasets. Marker genes for the ENS clusters were detected using a Wilcoxon test in SCANPY. Neuronal subclusters were labelled based on the expression of markers reported in [23].

Scanpro v0.4.1 [46] was used to test for differences in cell type proportions between young and aged mice, with sex (male or female) input as a covariate.

A pseudobulk approach was used to identify differentially expressed genes between aged and young mice for each cluster using PyDESeq2 [47,48] accessed via pertpy v1.3.0, using the design formula ∼sex + age. Of note pseudobulk samples were filtered to remove those with < 10 cells and < 1000 counts, and genes were filtered in decoupler-py v2.2.0 using decoupler.pp.filter_by_expr with default parameters to remove those with insufficient counts for statistical analysis. Contaminating mitochondrial genes were also filtered out before performing this analysis.

Gene set overrepresentation analysis was performed using g:Profiler [80] accessed programmatically using the R package gprofiler2_0.2.0 [81], using genes upregulated in young or aged mice (Padj < 0.05, log2 FC > 0.5) for each cluster as input (initially a threshold of Padj < 0.05, log2FC > 1 was used but returned very few terms, therefore we relaxed the threshold).

Gene set enrichment analysis [82] was performed using decoupler-py [83] for GO biological pathways and genes ranked (for each cluster) by their differential expression (t-value) between aged and young mice. A similar analysis was performed for EGC clusters only, using EGC1 and EGC2 markers as gene sets. EGC1 and EGC2 markers (Padj < 0.05, log2FC > 1) were calculated by direct comparison of these clusters using a Wilcoxon test in Scanpy, separately for the small intestine and colon.

### Xenium spatial transcriptomics

FFPE tissue blocks (multi-region gut rolls and brains) were prepared as described for histopathology. FFPE tissue blocks were then sectioned at 5 µm and mounted onto Xenium slides according to the 10x Genomics workflow (CG000578). Sections were subsequently deparaffinised and de-crosslinked according to the 10x Genomics workflow (CG000578) to enable mRNA accessibility. The 10x Genomics pre-designed Xenium Prime 5K Mouse Pan-Tissue and Pathways Gene Expression Panel was combined with a custom 100-gene add-on panel, applied to the tissue sections, and hybridised for approximately 18 h at 50°C. These pre-designed and custom probes are flanked by two complementary sequences that independently hybridise to the target RNA and a third region that encodes a gene-specific barcode. Following hybridisation, excess unbound probes were washed away and a ligation reaction sealed the junction between the probe regions hybridised to RNA, generating a circular DNA probe. This ligation ensured a high level of probe specificity for the target region. The circular ligation products were enzymatically amplified, producing hundreds of copies of the gene-specific barcode. Autofluorescence quenching was then performed to reduce tissue autofluorescence and improve the signal-to-noise ratio. Next, nuclei were stained with DAPI to facilitate tissue and region-of-interest identification. All steps were performed according to the 10x Genomics workflow (CG000760). Finally, the samples were loaded into the Xenium Analyzer according to the 10x Genomics protocol (CG000584) for image processing, barcode decoding and transcript localisation using Xenium Analyzer Software versions 3.4.1.0 and 4.0.1.4 with onboard analysis versions 3.3.0.1 and 4.0.1.0. Cell segmentation was performed using the 10x Genomics Multimodal Cell Segmentation Kit, which utilises a combination of membrane, intracellular, ribosomal RNA and nuclear DAPI stains.

### Analysis of Xenium spatial transcriptomics data

Xenium segmentations were refined using Proseg [22]. The resulting dataset was analysed in the scverse [84] using primarily rapids-singlecell v0.16.0 (rapids-singlecell.scverse.org), which allows for GPU-accelerated analysis of large datasets, and SCANPY v1.12.2, using the AnnData data structure (anndata v0.13.2). QC metrics were calculated using rsc.pp.calculate_qc_metrics() and cells with < 20 counts were filtered from the dataset. The top 2000 most highly variable genes were detected using rapids-singlecell (flavor = ‘seurat_v3’) and used as input to PCA. The first 30 PCs were selected for dimensionality reduction (UMAP) and clustering using the Leiden algorithm (resolution 0.8). The resulting cluster 9, representing ENS cells, was further subclustered (resolution 0.1). Marker genes for each cluster were calculated using a Wilcoxon test in rapids-singlecell v0.16.0. Cell type labels for each cluster were inferred on the basis of the expression of known marker genes curated from the literature [85–87], cluster tissue location, and, for the brain data, prediction using celltypist v1.7.1 [88] with the Mouse_Whole_Brain model [89].

Gut regions (duodenum, jejunum ileum and colon) were annotated using QuPath 0.7.0 [90] and the morphology.ome.tif Xenium images. Annotations were saved in geojson format and, using geopandas functionality, added as meta data to the AnnData object.

We developed a python version of our CatsCradle package [55], which interfaces with rapids-singlecell, in order to investigate cellular neighbourhoods and tissue niches. Prior to CatsCradle analysis, a spatial neighbourhood graph was constructed, using cell centroid coordinates and the Delaunay triangulation in squidpy (v1.8.3), and edges < 100 µm retained (this filter was used to prevent non-biologically relevant connections between cells). Of note only cells within a tissue section are connected within the resulting graph. Using CatsCradle we extended our definition of neighbourhoods to include all neighbours up to and including 4th degree neighbours (extended neighbourhoods exhibit less noise). Based on the neighbourhood graph, we calculated a matrix where each row represents the neighbourhood of a specific cell, and columns represent cell types. Counts in the matrix represent numbers of a given cell type present in each cell’s neighbourhood. Of note, here we do not include self-interactions (i.e. the cell at the center of a neighbourhood is not included as part of its neighbourhood), and we filtered neighbourhoods consisting of < 5 cells from further analysis. To identify niches, we subjected this matrix to kmeans clustering, with k set to 30.

Scanpro v0.4.1 [46] was used to test for differences in cell type proportions, and proportions of niches, between young (n = 3) and aged mice (n = 3) per region (duodenum, jejunum, ileum and colon). Of note our dataset consisted of samples from 6 male biological replicates, in addition to one aged female gut. Although we included the female gut when performing dimensionality reduction and clustering, we did not include cells from this sample when comparing aged vs young mice. We also performed a technical replicate for one male gut roll sample where we experienced some tissue lifting. However, as cells from this replicate clustered with other samples, we included cells from both replicates in our analysis.

To investigate whether the number of enteric neurons in the duodenum differed between young and aged mice when normalised by duodenum length, we measured duodenum lengths (in the morphology.ome.tif images) using QuPath 0.7.0 [90]. We only used the 6 male samples and omitted the technical replicate with lifting for this analysis.

A pseudobulk approach was used to identify differentially expressed genes between aged and young mice for each cluster using PyDESeq2 [47–48] accessed via pertpy v1.3.0, using the design formula ∼age. Of note pseudobulk samples were filtered to remove those with < 10 cells and < 1000 counts, and genes were filtered in decoupler-py v2.2.0 using decoupler.pp.filter_by_expr with default parameters to remove those with insufficient counts for statistical analysis. We performed the DE analysis twice, once per region using all cells, and once subsampling the data to 1000 cells per cluster per mouse over the whole dataset.

The subsampled version of the analysis allowed us to compare numbers of differentially expressed genes between cell populations. We further filtered the subsampled analysis, and all volcano plot representations of results, to remove genes that likely result from imperfect segmentation resulting in the misassignment of a small number of transcripts from neighbouring cells. First, the mean normalised expression profile of 1st degree, non-cell type neighbours of each cell type was calculated. Next, the log2 fold change between this expression profile and the mean normalised cell type expression profile was calculated. DE genes were then filtered for those log2 FC > 0 (i.e. more highly expressed in a cell population than its immediate neighbours within the tissue).

We further reanalysed glial populations. Cells from each glial cluster were extracted, and principal components were calculated using the top 1000 most variable features identified using rapids-singlecell (flavor = ‘seurat_v3’). After PCA, dimensionality reduction was performed using the UMAP algorithm (top 30 harmony dimensions) and subjected to Louvain clustering various resolutions. The following final cluster resolutions were chosen (EGCs – 0.5, ependymal – 0.6, astrocyte 1 – 0.7, astrocyte 2 -0.5, oligodendrocytes -0.5, OPCs -0.5). A lower resolution of 0.3 was also chosen for coarser-grained EGC analysis, and subclusters with similar expression profiles merged, resulting in an extraganglionic EGC1 cluster, present throughout the wall of the gut, an intraganglionic EGC2 cluster, and a Schwann-cell like cluster located in the mesentery. Inspection of markers for the EGC1 and EGC2 clusters revealed they were analogous to those present in our single nuclei dataset.

We also reanalysed enteric neurons (ENCs). First, we followed the same protocol as for glial clusters, with a Leiden clustering resolution of 1. After this initial subclustering, we removed subclusters with low expression of Elavl4 or high expression of Sox10, which we deemed likely to be artifacts due to imperfect segmentation/z-stack contamination. We then reclustered the data using a resolution of 0.6, and merged clusters with similar expression profiles. We labelled these subclusters based on the expression of markers reported in [23], except for the colon-specific subcluster we designated as ENC13, which did not have a counterpart in the Morarach et al., (2021) dataset [23].

Marker genes for glial and neuronal subclusters, and marker genes for gut regions, within each neuronal subcluster, were calculated using a Wilcoxon test in in rapids-singlecell v0.16.0. Additionally, a pseudobulk approach was used to identify differentially expressed genes between aged and young mice for each neuronal subcluster using PyDESeq2 [47–48], as described for cell types.

To calculate gliocentric neighbourhood types (analysis performed separately for each brain/enteric glial cluster) using CatsCradle [55] we extended our definition of neighbourhoods to include 2nd degree neighbours (extended neighbourhoods exhibit less noise). We then subset the neighbourhood graph to only retain neighbourhoods including glial cells of a given cluster. Based on this graph we calculated a matrix where each row represents the neighbourhood of a specific glial cell, and columns represent cell types in those neighbourhoods. Counts in the matrix represent numbers of a given cell type present in each glial cell’s neighbourhood. Of note, here we do not include self-interactions (i.e. the glial cell at the center of a neighbourhood is not included as part of its neighbourhood), and we filtered neighbourhoods consisting of < 3 cells Dimensionality reduction using UMAP was performed directly on this matrix, and clustering using the Leiden algorithm in rapids-singlecell. A clustering resolution of 0.5 was used for all glial populations apart from OPCs, where a resolution of 0.6 was used. Cell types differently present in each neighbourhood were detected using a Wilcoxon test (rapids-singlecell), comparing each neighbourhood type to the union of all other neighbourhood types.

Scanpro v0.4.1 [46] was used to test for differences in glial and neuronal subtype proportions, and gliocentric neighbourhood proportions, between young and aged mice as described for cell types. Additionally, Scanpro v0.4.1 [46] was used to test for differences in enteric neuronal subtype proportions between gut regions, using mouse as a covariate. Of note, data from the female gut roll was included in this analysis.

We performed neighbourhood enrichment analysis and calculated p-values (upper tail, one-sided) for whether enteric neuronal subtypes are more commonly neighbours in the tissue than expected by chance, using CatsCradle and the 1^st^ degree spatial neighbourhood graph. Of note, for this analysis the previously calculated neighbourhood graph was subset to include only cells that belong to enteric neuronal subtypes within a gut region. CatsCradle calculates p-values for neighbourhood enrichment analytically using a hypergeometric test on the edges of the spatial graph of cells, where the arguments to where the arguments to the scipy.stats.hypergeom.sf() function are as follows: k = number of edges between cell type A and B, n = number of edges between cell type B and any other cell type, N = number of edges between cell type A and any other cell type, M = the total number of edges in the graph.

## Statistical analysis

Experiments were performed without investigator blinding – expect for histopathology evaluation. Bioinformatics statistical analyses were performed using R and python, as described in the corresponding Methods sections and P values adjusted using the Benjamini-Hochberg method. All other data were compiled in Microsoft Excel or RStudio and visualisation and statistical analyses were performed using GraphPad Prism v10.3.1 software (GraphPad). Normality was assessed using the Shapiro-Wilk test. Two groups (young and aged) were compared throughout. Normally distributed data were compared using unpaired two-tailed t-tests, followed by Welch’s correction test for non-equal standard deviations. Non-normally distributed data were compared using unpaired two-tailed Mann–Whitney U-tests. Where multiple two-group comparisons were made, P values were adjusted using the Holm-Šídák method. Statistical significance was defined as P (or Padj) < 0.05 and values 0.05 ≤ P(adj) < 0.1 are described as trends. Only these values are shown in the figures. In bar plots, each datapoint represents data from one animal and error bars represent mean ± standard error of the mean (s.e.m.). Exact n values and statistical approaches are detailed in the figure legends.

## Data visualisation

Data was visualised using GraphPad Prism v10.3.1, the python SCANPY v1.12.2, matplotlib v3.11.1, plotnine v0.15.7 and pertpy v1.3.0 packages, and the R ggplot2 v4.0.2 package. Additionally, Xenium data was visualised using 10x Genomics Xenium Explorer 4.11. Figures were created using Adobe Photoshop 2026, Adobe Illustrator v30.2.1, Inkscape (v1.4.4) and BioRender.com.

## Notes

### Competing Interest Statement

The authors have declared no competing interest.

