## Supplementary Figures for "Differential consequences of ageing in the enteric and central nervous system"

### Supplementary figure legends

#### Supplementary Figure 1

a, b) Percentages of ganglia grouped by number of neurons per ganglion (b) and percentages of intra- and extra- ganglionic EGCs relative to total EGCs in the colon myenteric plexus (b). Related to Fig. 1f-k.

c) Representative confocal microscopy images of ileum myenteric plexuses from a young (3 months) *Yeti* mouse, immunostained for GFP (IFNγ), S100b and CD45. Left, CD45/S100β merge; right, S100b/GFP merge. Blue arrow heads indicate that all the IFNγ-expressing cells (GFP+) are immune cells (CD45+). Scale bars, 50 µm.

d-f) Representative confocal microscopy images of jejunum myenteric plexuses from young (2-3 months, n=8) *Yeti* mice, immunostained for HuC/D and SOX10 and combined with RNAscope for *Cxcl10* and DAPI (d), with quantifications (e, f). Densities of *Cxcl10*+ and *Cxcl10*+SOX10+ cells (e) and percentages of *Cxcl10*+SOX10+ cells among total *Cxcl10*+ and among total SOX10+ cells (f). Left, merge image; right, same field without DAPI. Filled and open arrowheads indicate SOX10+ *Cxcl10*+ and SOX10- *Cxcl10*+ cells respectively. Scale bars, 20 µm (d).

g-j) Flow cytometry quantification of CD4 cells (g) and IFNγ-expressing CD8 (h), NK (i), and γδ T (j) cells from spleen, small intestine (all segments) and colon lamina propria of young (2-4 months, n=3-11) and aged (23-24 months, n=3-8) *Sox10-CreERT2(Ser26); Rosa26-tdTomato* mice. Data are pooled from two independent experiments – except for NK cells.

Data are mean ± s.e.m; each datapoint represents data from one animal (e,f, g-j). Statistical analysis: multiple two-tailed unpaired Mann-Whitney U-tests with Holm-Šídák correction (g-j).

#### Supplementary Figure 2

a) Representative confocal microscopy images of jejunum myenteric plexuses from young (2 months, top) and aged (24 months, bottom) *Sox10-Cre; Rosa26-Sun1/sfGFP* mice, immunostained for GFP, HuC/D and SOX10. Left, merge of all channels; middle, HuC/D and SOX10 composite; right, GFP. Scale bars, 50 µm.

b) Dotplot representing the level of expression of marker genes (top 5) for small intestine (SI) enteric glial cell (EGC) clusters. The colour scale represents the mean expression level; dot size represents the percentage of cells with non-zero expression within a given population.

c) Dotplot representing the level of expression of marker genes (top 5) for colon enteric glial cell (EGC) clusters. The colour scale represents the mean expression level; dot size represents the percentage of cells with non-zero expression within a given population.

d) Dotplot representing the level of expression of marker genes (top 5) for small intestine (SI) enteric neuronal cell (ENC) clusters. The colour scale represents the mean expression level; dot size represents the percentage of cells with non-zero expression within a given population.

e) Dotplot representing the level of expression of marker genes (top 5) for colon enteric neuronal cell (ENC) clusters. The colour scale represents the mean expression level; dot size represents the percentage of cells with non-zero expression within a given population.

f) GSEA enrichment plot showing the distribution of EGC2 (left) or EGC1 (right) colon marker genes across genes ranked by their differential expression (t-values) between young and aged colon EGC1s (left) or colon EGC2s (right). Top: Running enrichment score (ES) along the ranked list; the peak indicates the maximum deviation from zero. Middle: Vertical lines marks indicate the positions of individual genes within the ranked list. Bottom: Distribution of the ranking metric (t-value) across profiled genes.

#### Supplementary Figure 3

Volcano plots showing mean $log_2$-transformed fold change (log_fc; x axis) and significance ($-log_{10}$ fdr; y axis) for genes differentially expressed genes (aged (n = 8) vs young (n = 8) mice) for each ENS population in the small intestine snRNA-seq dataset.

#### Supplementary Figure 4

Volcano plots showing mean $log_2$-transformed fold change (log_fc; x axis) and significance ($-log_{10}$ fdr; y axis) for genes differentially expressed genes (aged (n = 8) vs young (n = 8) mice) for each ENS population in the colon snRNA-seq dataset.

#### Supplementary Figure 5

Representative multi-region gut roll and coronal brain section from a young mouse, with individual cell populations highlighted in red.

#### Supplementary Figure 6

Dotplot representing the level of expression of marker genes (top 5) for coarse-grained cell populations identified in Xenium data. The colour scale represents the scaled mean expression level; dot size represents the percentage of cells with non-zero expression within a given population.

#### Supplementary Figure 7

Volcano plots showing mean $log_2$-transformed fold change (log_fc; x axis) and significance (-log10 fdr; y axis) for differentially expressed genes (aged (n = 3) vs young (n = 3) mice) in neuronal populations of the gut and brain (Xenium data). Genes have been filtered to show only those with greater expression in a given glial population than in its immediate neighbourhood.

#### Supplementary Figure 8

Volcano plots showing mean $log_2$-transformed fold change (log_fc; x axis) and significance (-log10 fdr; y axis) for differentially expressed genes (aged (n = 3) vs young (n = 3) mice) in glial populations of the gut and brain (Xenium data). Genes have been filtered to show only those with greater expression in a given glial population than in its immediate neighbourhood.

#### Supplementary Figure 9

a) Heatmap showing $log_2$ FC for astrocyte activation signature genes [67-68] in aged (n = 3) vs young (n = 3) mice for glial populations of the gut and the brain. Asterisks denote significant differential expression ($P_{adj} < 0.05$).

b) Heatmap showing $log_2$ FC for H. polygyrus/IBD signature genes [24] in aged (n = 3) vs young (n = 3) mice for glial populations of the gut and the brain. Asterisks denote significant differential expression ($P_{adj} < 0.05$).

c) UMAP showing Xenium EGC data coloured by coarse-grained EGC population. EGC1 – extraganglionic, EGC2 – intraganglionic, SC – schwann cell (located in mesentery). Any subclusters which are significantly ($P_{adj} < 0.05$) proportionally increased or decreased in aged (n = 3) vs young (n = 3) animals are denoted with a red or blue asterisks respectively in the legend.

d) UMAP showing Xenium EGC data coloured the expression level of markers for each coarse-grained EGC population shown in (c).

e-g) UMAPs showing Xenium e) ependymal f) astrocyte 1 g) OPC data. Coloured by subcluster (left) and age (right). Any subclusters which are significantly ($P_{adj} < 0.05$) proportionally increased or decreased in aged (n = 3) vs young (n= 3) animals are denoted with a red or blue asterisks respectively in the legend.

h) UMAP of oligodendrocyte neighbourhoods identified in Xenium data, coloured by neighbourhood type. Any neighbourhood types which are significantly (padj < 0.05) proportionally increased or decreased in aged (n = 3) vs young (n= 3) animals are denoted with a red or blue asterisks respectively in the legend.

### Supplementary Figures

#### Supplementary Figure 1

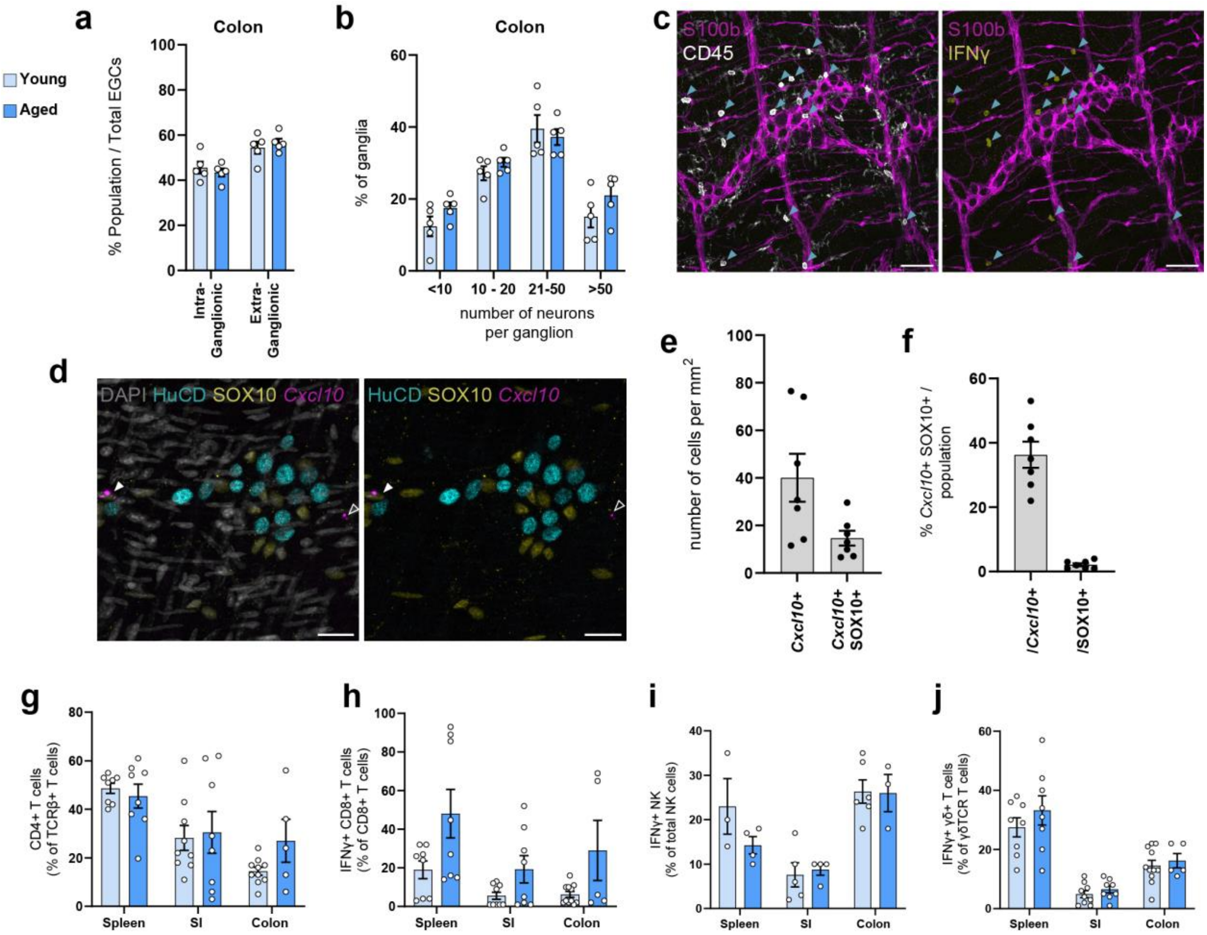

### Supplementary Figure 2

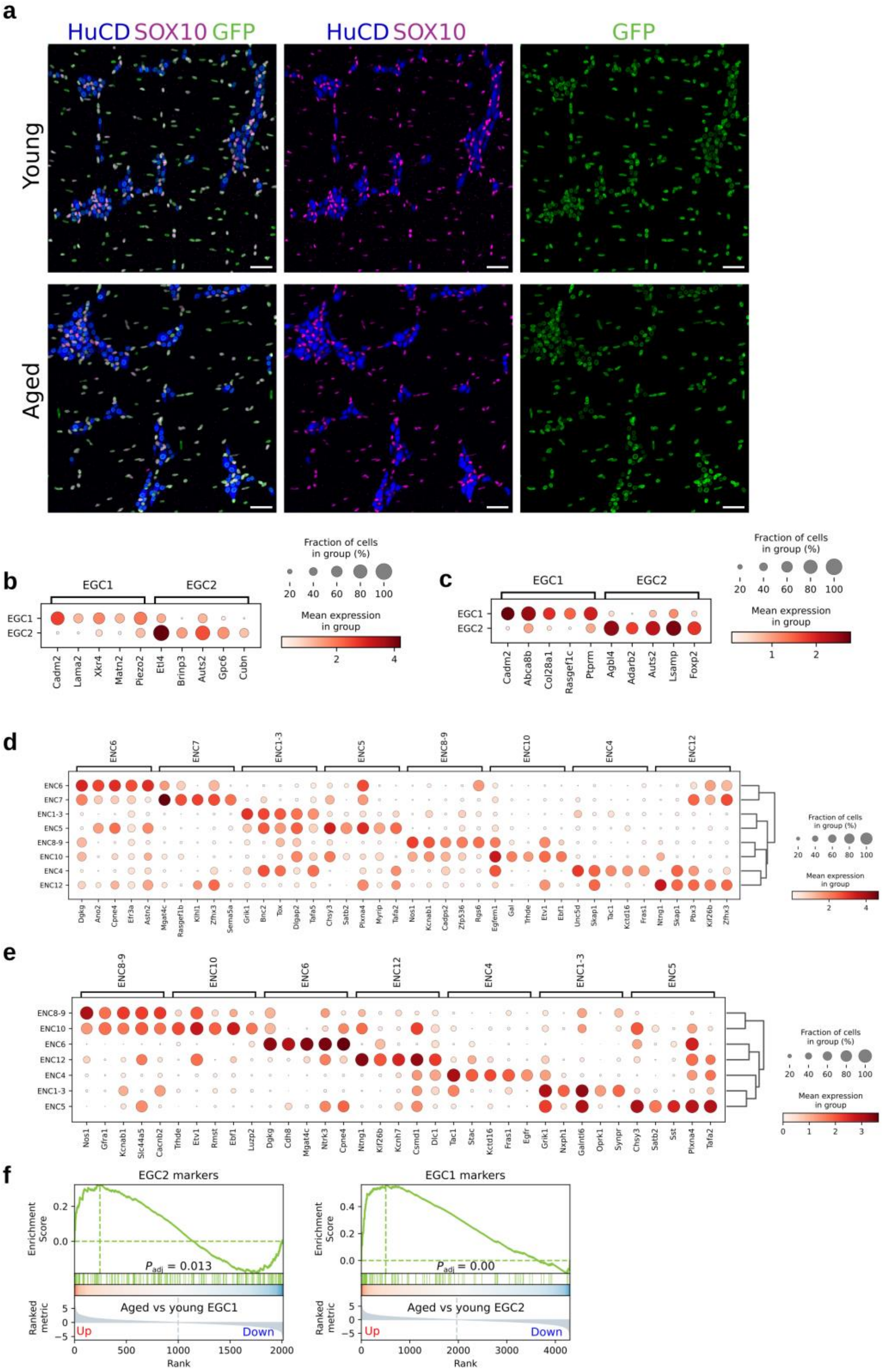

### Supplementary Figure 3

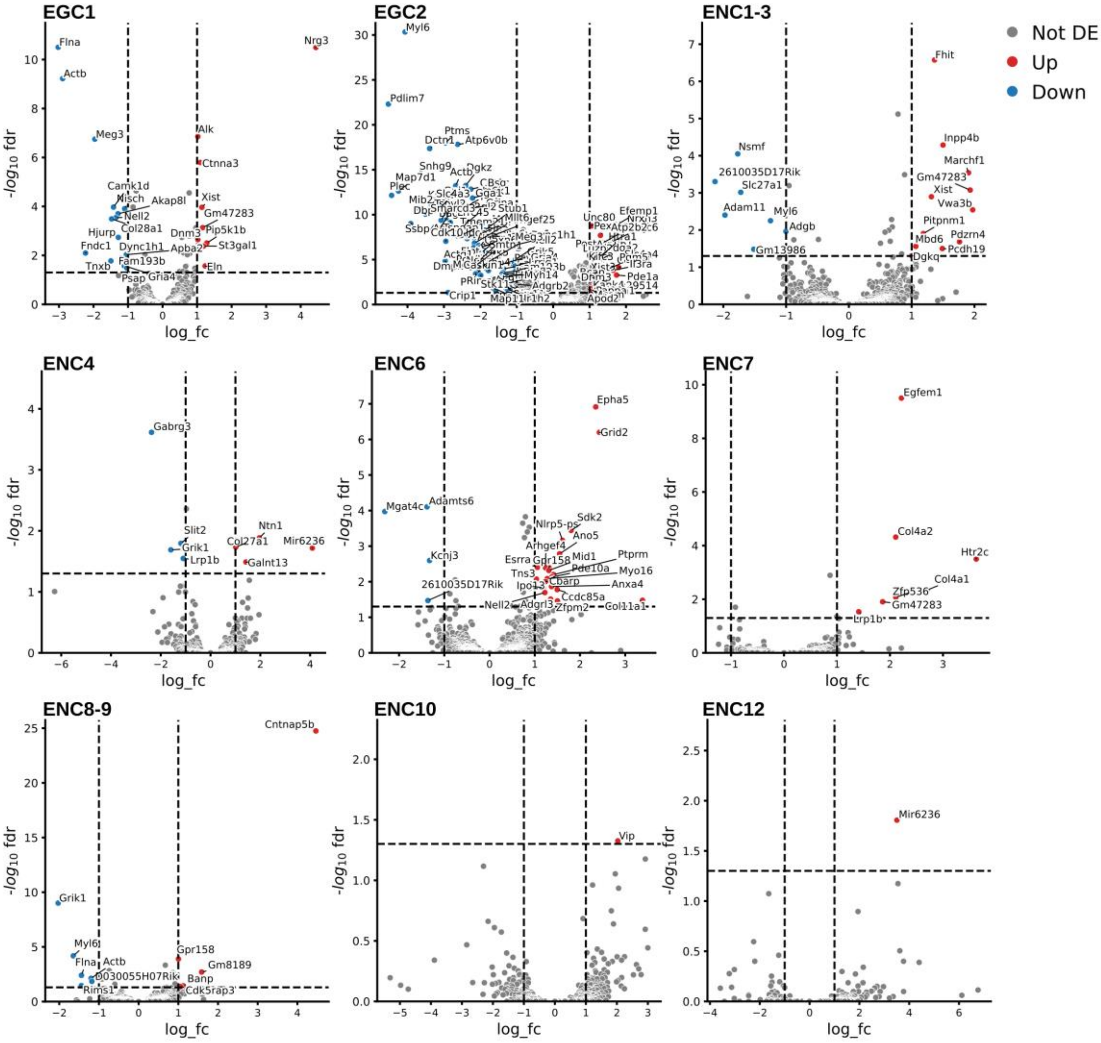

### Supplementary Figure 4

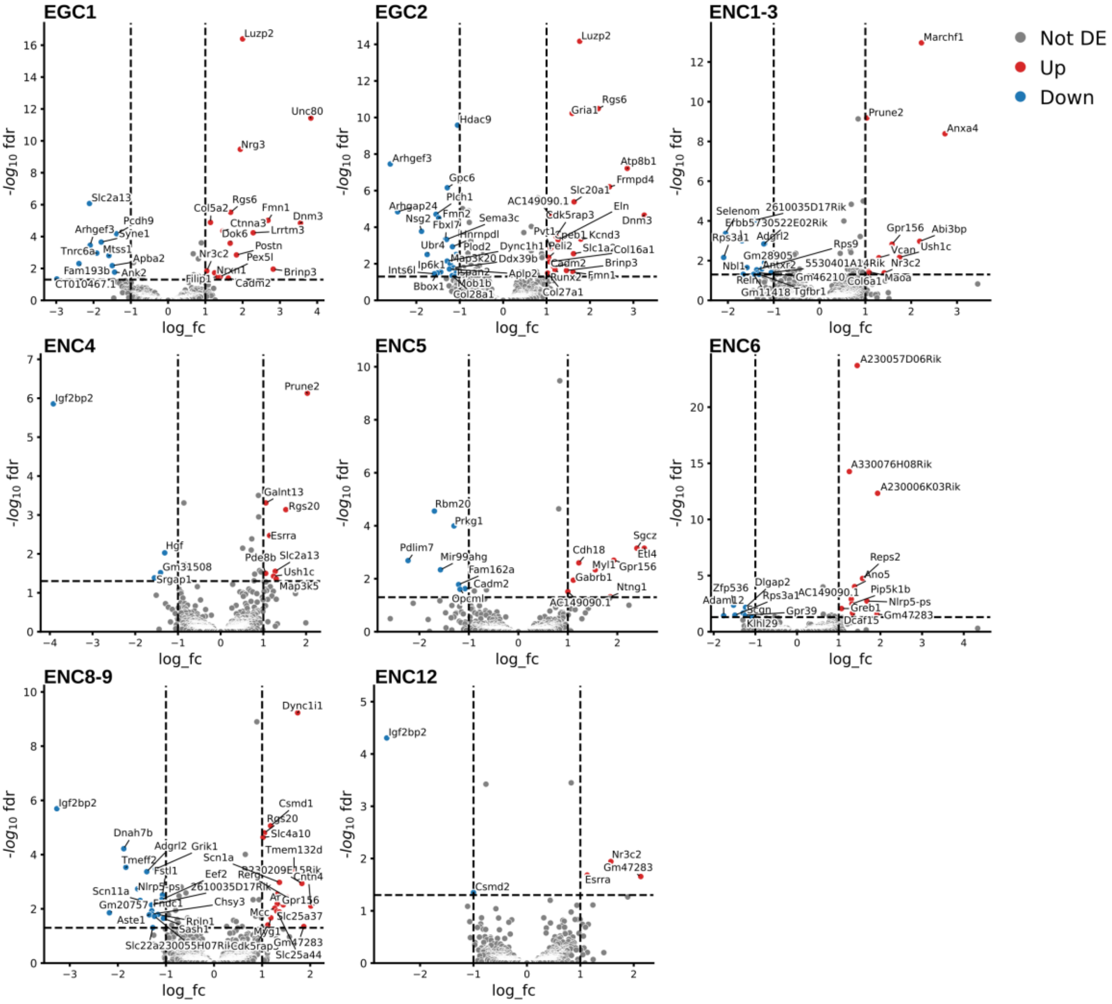

### Supplementary Figure 5

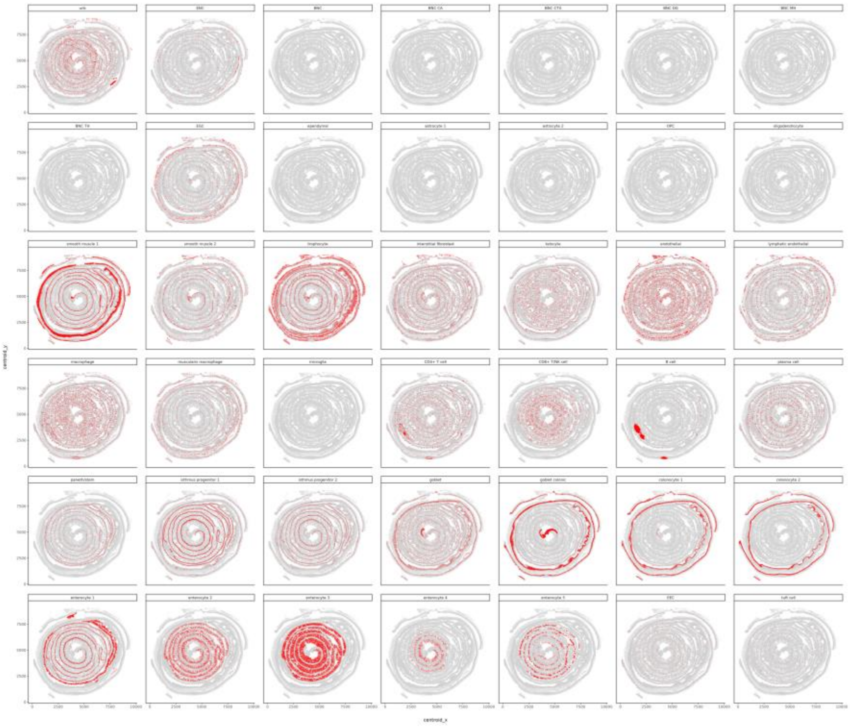


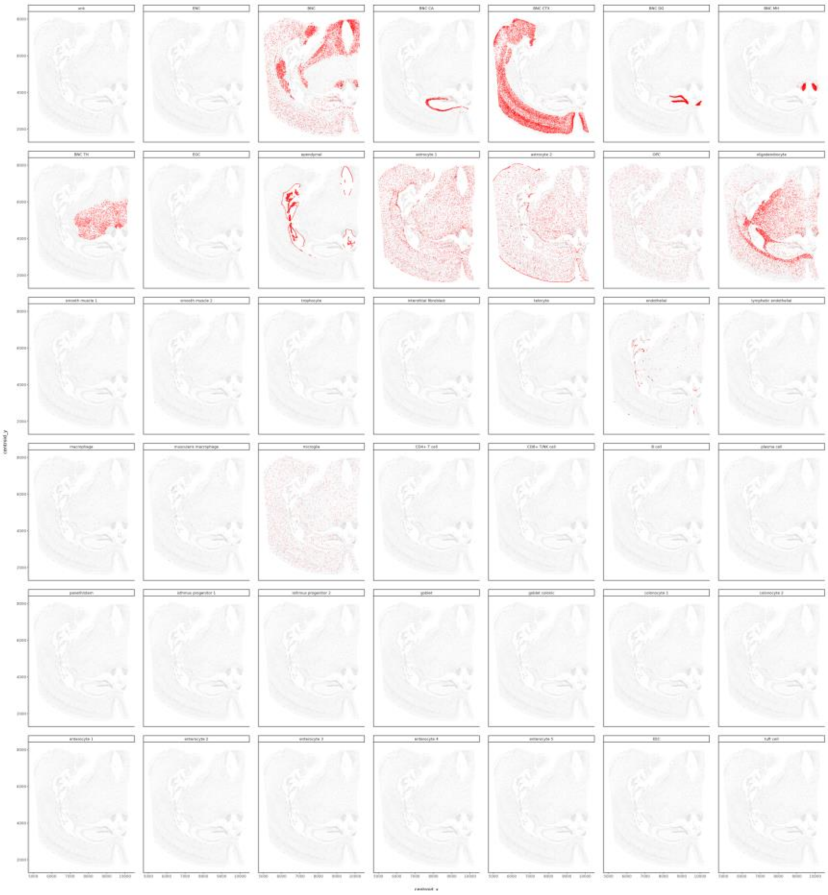

### Supplementary Figure 6

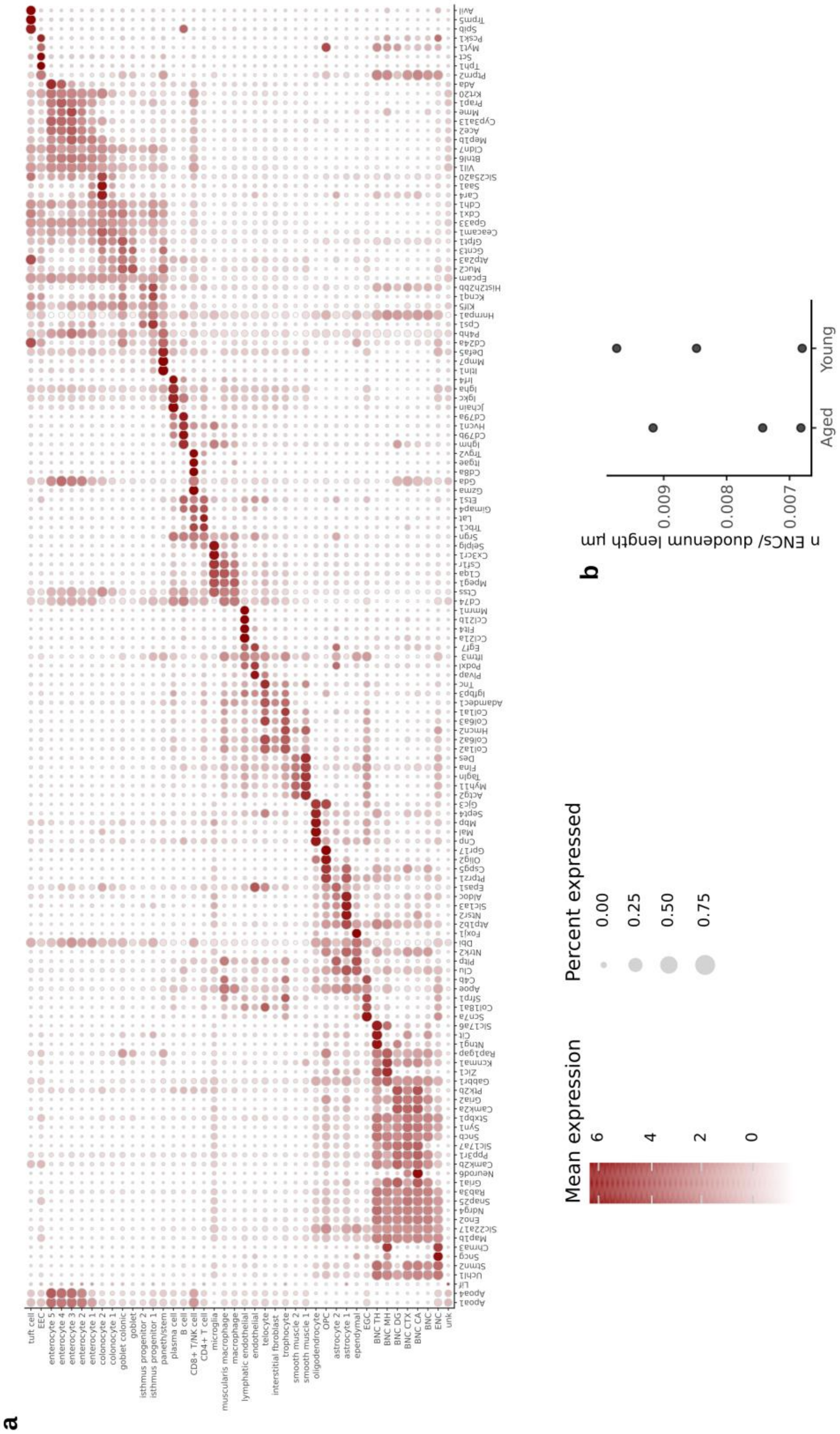

### Supplementary Figure 7

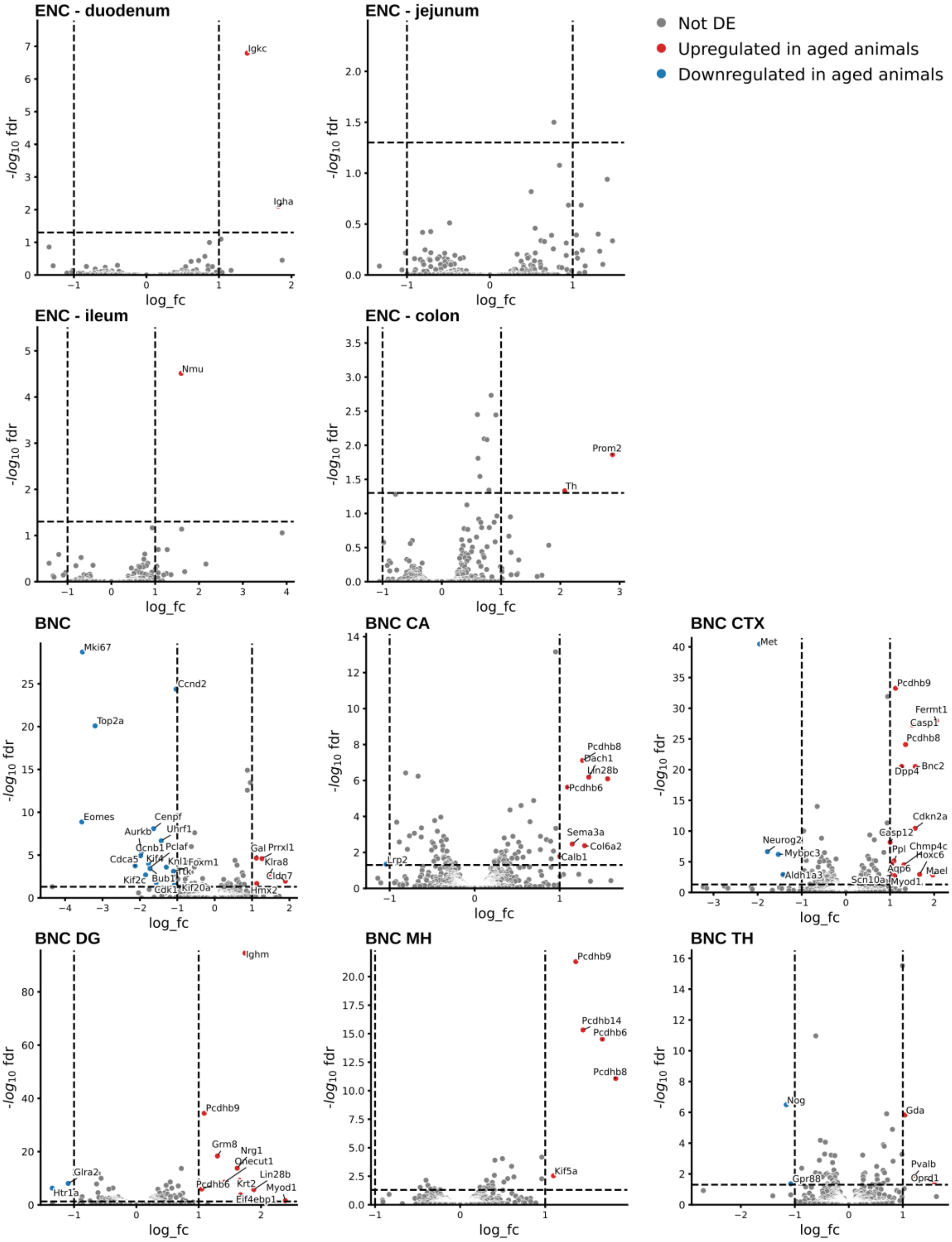

### Supplementary Figure 8

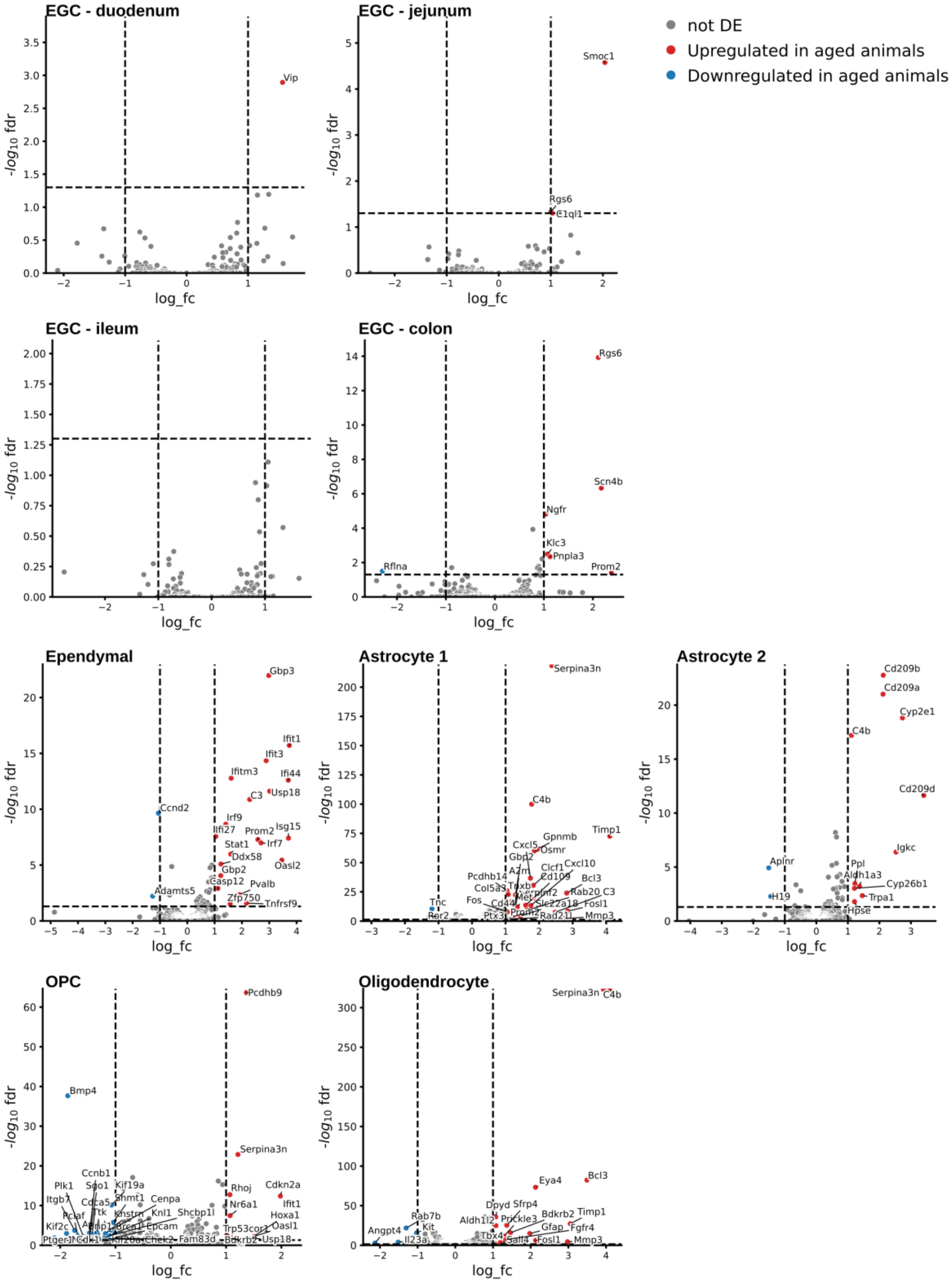

### Supplementary Figure 9

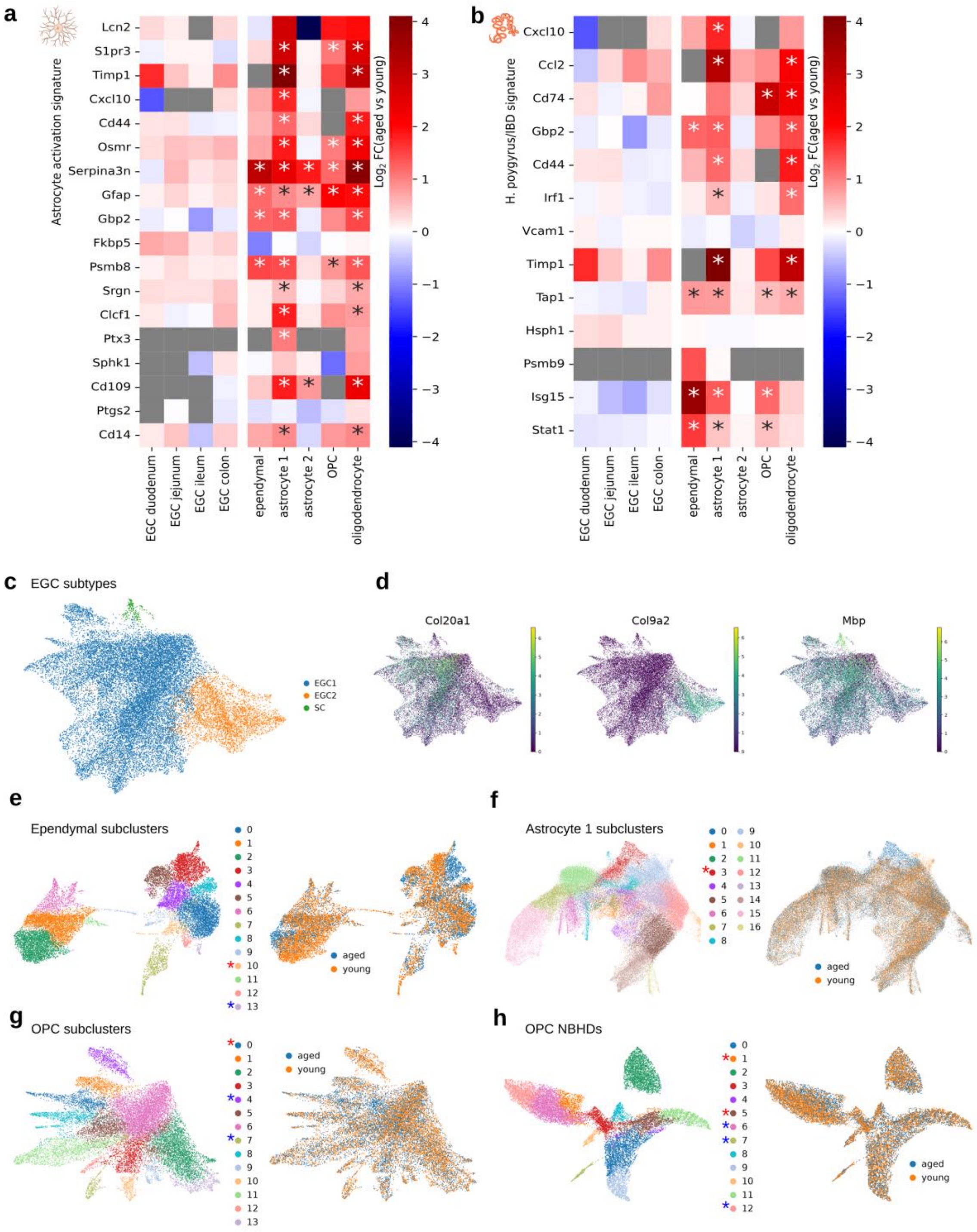
